# Single-cell transcriptomics reveals holistic intestinal remodeling and a novel FXR/NR4A1-IGF2 regulatory axis driven by dietary bile acids in leopard coral grouper (*Plectropomus leopardus*)

**DOI:** 10.64898/2026.12.01.770669

**Authors:** Haobo Zhang, Qian Zhou, Kang Ning

**Affiliations:** State Key Laboratory of Mariculture Biobreeding and Sustainable Goods, Qingdao, 266071, Shandong, China; Key Laboratory of Molecular Biophysics of the Ministry of Education, Hubei Key Laboratory of Bioinformatics and Molecular-imaging, Center of AI Biology, Department of Bioinformatics and Systems Biology, College of Life Science and Technology, Huazhong University of Science and Technology, Wuhan, 430074, Hubei, China; Yellow Sea Fisheries Research Institute, Chinese Academy of Fishery Sciences/Key Laboratory for Sustainable Development of Marine Fisheries, Ministry of Agriculture; Shandong Key Laboratory for Marine Fishery Biotechnology and Genetic Breeding; Laboratory for Marine Fisheries Science and Food Production Processes, Pilot National Laboratory for Marine Science and Technology (Qingdao), Qingdao, 266071, Shandong, China

## Abstract

Dietary bile acids affect intestinal barrier function, nutrient processing and immune regulation in fish, but the cellular mechanisms underlying these effects remain unclear. Here we used single-cell RNA sequencing to profile 21,997 intestinal cells from juvenile leopard coral grouper (*Plectropomus leopardus*) fed control or bile acid-supplemented diets. At the whole-organ level, bile acid supplementation triggered a coordinated, multi-lineage remodeling across epithelial, immune, and vascular compartments. Specifically, it increased goblet cell abundance and the expression of mucin- and tight junction-related genes, indicating enhanced intestinal barrier function. Epithelial cells showed increased expression of genes involved in nutrient processing and transport. Simultaneously, immune cells shifted towards an anti-inflammatory profile, characterized by an increased proportion of regulatory T cells and an enhanced anti-inflammatory signature in macrophages. Crucially, we uncovered a previously unrecognized mechanism in goblet cells where bile acids activate both FXR and NR4A1 to promote IGF2 signaling, thereby driving barrier-related gene expression. Knockdown experiments functionally validated this novel FXR/NR4A1-IGF2-barrier regulatory axis. Together, these findings reveal how dietary bile acids reshape the intestinal cellular landscape, and identify FXR/NR4A1-IGF2 signaling as a potential mechanism linking bile acid to intestinal homeostasis in fish.

## Introduction

Aquaculture plays a vital role in safeguarding global food security by providing a sustainable supply of high-quality animal protein. However, the rapid expansion of intensive farming practices frequently induces metabolic disorders and intestinal enteritis in farmed fish, which severely compromises production yield and economic efficiency^1, 2^. Furthermore, the reliance on antibiotics to control intestinal diseases poses substantial risks to food safety and ecological sustainability^3^. Consequently, developing green, safe, and effective nutritional strategies to reduce antibiotic usage and promote healthy aquaculture has become an urgent priority. The fish intestine plays a central role in nutrient absorption and host defense^4^. Its structural and functional integrity supports nutrient utilization, growth and health, making dietary modulation of intestinal function an important focus of green fish nutrition research. Bile acids, which facilitate lipid digestion and absorption, have attracted increasing interest as eco-friendly, antibiotic-alternative dietary supplements to enhance production efficiency and health in farmed fish^5, 6^. Dietary bile acid supplementation has been shown to improve growth and feed utilization and increase intestinal digestive enzyme activity in *Plectropomus leopardus*^7^. In *Micropterus salmoides*, bile acid supplementation can also alleviate growth impairment, lipid accumulation and adverse changes in intestinal health^8^. Moreover, in an experimental enteritis model in *P. leopardus*, dietary bile acids reduce intestinal structural damage and inflammation^9^. These findings suggest that the benefits of dietary bile acids may involve multiple aspects of intestinal function. However, how supplementation elicits intestinal responses that contribute to these phenotypic improvements remains to be clarified.

Intestinal function is sustained by the coordinated activities of distinct cell populations. For example, absorptive epithelial cells mediate nutrient uptake^4, 10^, goblet cells support mucosal defense through mucus secretion^11, 12^, and immune cells regulate local immune responses^13, 14^. Previous studies have shown that intestinal responses to nutritional and environmental changes are cell-type specific, involving shifts in metabolic, immune and other functional programmes across multiple cell populations^14–16^. Therefore, intestinal changes associated with bile acid supplementation may involve concurrent alterations in cellular composition, changes in the functional states of individual cell types, and remodeling of intercellular signaling. Single-cell RNA sequencing enables the characterization of transcriptional heterogeneity across intestinal cell populations, providing an approach to identify bile acid-responsive cells and explore their functional changes.

Bile acid receptor signaling provides a potential regulatory basis for these cellular responses^17,18^. The canonical bile acid receptors farnesoid X receptor (FXR) and G protein-coupled bile acid receptor 1 (TGR5) mediate diverse aspects of intestinal physiology^19–21^. The FXR agonist obeticholic acid can ameliorate intestinal barrier disruption associated with short bowel syndrome^22^, whereas TGR5 signaling regulates intestinal stem cell activity and epithelial regeneration^23^. Bile acids also influence immune cell differentiation. Lithocholic acid derivatives modulate T cell differentiation^24^, with isoallolithocholic acid enhancing regulatory T (Treg) cell differentiation in a manner dependent on nuclear receptor subfamily 4 group A member 1 (NR4A1)^25^. In zebrafish, studies have linked bile salt-FXR signaling to intestinal microbial metabolism and revealed the effects of FXR on intestinal epithelial gene expression^26^. These findings provide a foundation for understanding the intestinal actions of bile acids. Linking changes in bile acid receptor signaling and cellular function to intestinal phenotypes would provide deeper insight into the cellular and molecular basis of the physiological effects of dietary bile acid supplementation.

Here, we performed single-cell RNA sequencing of the intestine of juvenile *P. leopardus* to systematically investigate the potential mechanisms underlying the beneficial effects of dietary bile acids. By comparing intestinal single-cell transcriptomic profiles between the control and bile acid-supplemented groups, we characterized changes in cellular composition and functional states. Analyses of epithelial differentiation-associated patterns and inferred intercellular communication further linked these changes to intestinal function. Receptor-focused analyses identified FXR and NR4A1 as key regulators, informing a mechanistic framework connecting dietary bile acid supplementation, receptor-associated signaling, downstream functional gene expression and improved intestinal phenotypes. Gene knockdown experiments provided functional support for the involvement of FXR and NR4A1 in the associated signaling pathways. Together, our study provides a cellular perspective on the intestinal effects of dietary bile acids and identifies potential links between receptor-associated signaling and intestinal barrier regulation.

## Results

### Dietary bile acids drive extensive remodeling of the single-cell landscape

To investigate the effects of dietary bile acid on *Plectropomus leopardus*, we carried out single-cell RNA sequencing (scRNA-seq) to characterize cell-type-specific changes in the intestine. Four-month-old juvenile fish were fed either a normal diet (ND group) or a bile acid-supplemented diet (BA group) for 8 weeks, after which the intestinal samples were collected for scRNA-seq analysis (**Figure 1A**). Following rigorous quality control, we obtained a total of 21,997 high-quality intestinal cells **(Figure S1)**. Dimensionality reduction using uniform manifold approximation and projection (UMAP) categorized these cells into 31 major clusters **(Figure S2)**. Based on the highly expressed marker genes, these clusters were further annotated into 12 cell types, including immune cells (leukocytes, B cells, T cells, macrophages, neutrophils, and other immune cells), epithelium-associated cells (epithelial cells, goblet cells, and mesenchymal cells), vasculature-associated cells (vascular endothelial cells and vascular smooth muscle cells), and neuronal cells (**Figures 1B and S3)**. All 12 cell types were represented in both the ND and BA samples, with goblet cells, mesenchymal cells, and neuronal cells accounting for relatively large proportions in both groups (**Figure 1C**).

**Figure 1.**
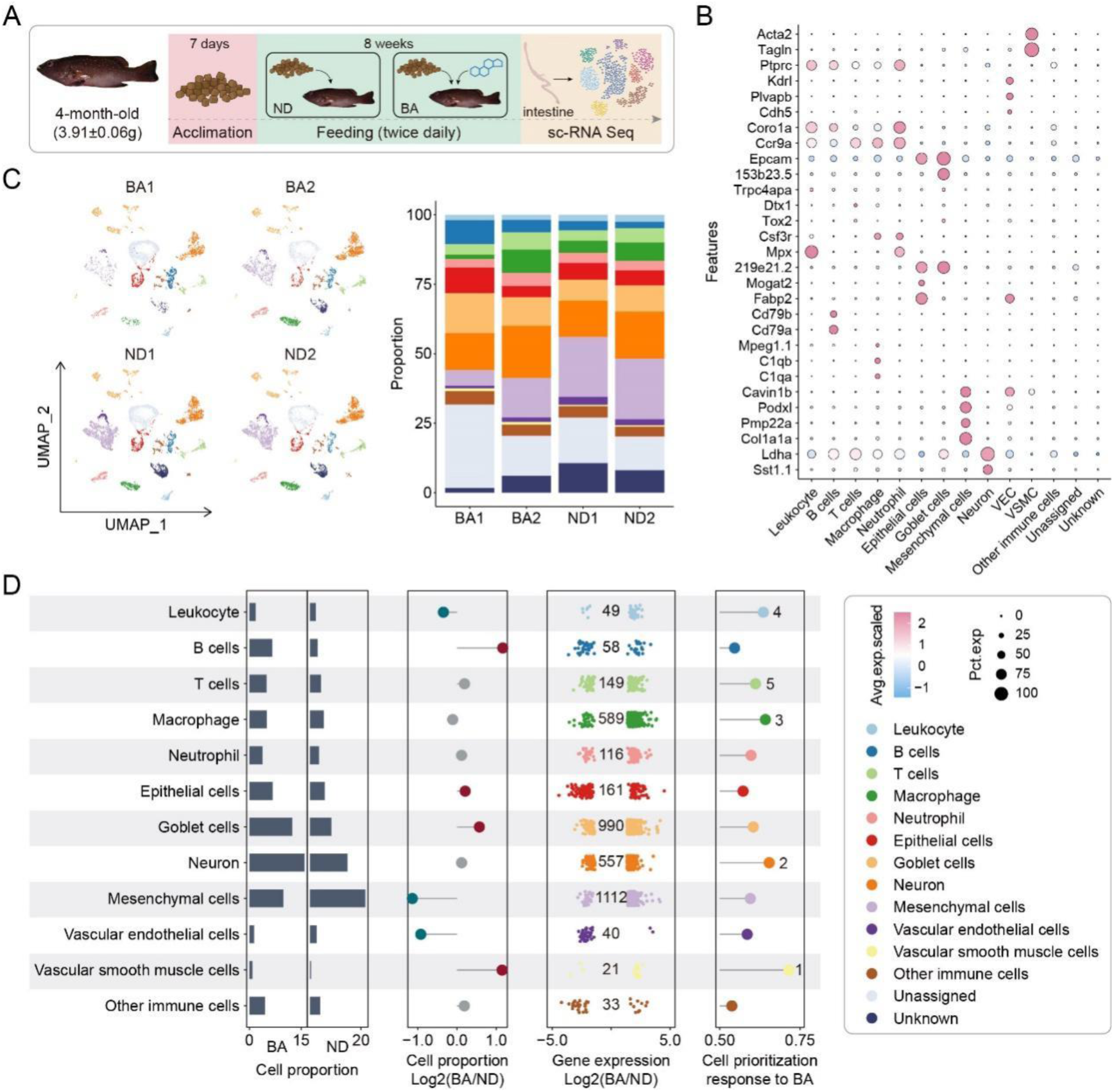
Dietary bile acids drive extensive remodeling of the single-cell landscape. **(A)** Schematic of single-cell sequencing of the intestinal samples from the ND and BA groups. **(B)** Expression patterns of the representative marker genes. The color intensity indicates the relative expression levels of each marker gene, while the size of the dots encodes the percentage of cells expressing that gene. **(C)** UMAP plots illustrate the distribution of different cell types across ND and BA samples. Each point represents a cell, and different colors represent different cell types. **(D)** Single-cell analysis reveals cellular differences between ND and BA groups. From left to right: average proportions of each cell type; log2 fold-change in cell proportions between BA and ND groups, with red indicating upregulation of the cell type in the BA group, blue indicating downregulation, and gray indicating |log2FC| < 0.2; log2 fold change in gene expression between BA and ND groups, with differentially expressed genes (DEGs) colored by cell type and the number of DEGs indicated at the middle of the points; cell-type prioritization in response to bile acid treatment, with the top5 mostly affected cell types highlighted by numerical labels. ND, normal diet; BA, bile acid; VEC, vascular endothelial cells; VSMC, vascular smooth muscle cells.

We next examined the changes in cellular composition and gene expression following bile acid supplementation (**Figure 1D**). Cell perturbation analysis using Augur revealed that vascular smooth muscle cells (VSMCs) and neuronal cells were the top 2 cell types responsive to bile acid treatment. VSMCs exhibited markedly increased abundance in the BA group compared to the ND group (log2FC = 1.15, **Table S1**). Macrophage, leukocyte, and T cells also showed high Augur prioritization scores. The distribution of immune cells revealed marked disparities between ND and BA groups, characterized by a pronounced expansion of B cells in the BA group (log2FC = 1.17). The overall abundance of T cells showed no significant changes; however, T cells were observed to form two distinct clusters. Based on the expression of T cell subtype marker genes, these two clusters were annotated as Th17 cells (*Il23r*) and Treg cells (*Foxp3b*, *Cd4-1*, and *Il2rb*) ^27^ **(Figure S4A)**. Notably, the abundance of Treg cells, an anti-inflammatory subtype, was markedly increased in the BA group (log2FC = 0.64, **Figure S4B**), corresponding to the reduced inflammatory phenotype following bile acid supplementation. Epithelial-related cells in the BA group also exhibited marked changes, including an increase of epithelial cells (log2FC = 0.21) and goblet cells (log2FC = 0.57), as well as a decrease of mesenchymal cells (log2FC = −1.14) (**Figure 1D**). Previous studies have reported the close associations between tissue injury, inflammation, and epithelial-mesenchymal transition (EMT) ^28, 29^. We hypothesize that dietary bile acids may promote the differentiation of epithelial cells into goblet cells while downregulating EMT, thereby enhancing intestinal barrier function and reducing the inflammation risk. Furthermore, we found that mesenchymal cells and goblet cells exhibited the largest numbers of differentially expressed genes (DEGs), suggesting their pivotal role in the phenotypic alterations observed in the BA group. Overall, these findings indicate that dietary bile acids exert multifaceted effects across intestinal cell populations, which are closely associated with the accelerated growth and ameliorated inflammatory status.

### Pseudotime analysis suggests a shift towards the goblet cell lineage in the BA group

Based on the hypothesis that dietary bile acids modulate epithelial cell differentiation, we conducted pseudotime analysis to investigate their impact on epithelial cell fate dynamics (**Figure 2A**). Compared to the ND group, the BA group showed a pseudotime distribution consistent with increased goblet cell differentiation and reduced EMT-associated transcriptional changes (**Figure 2B**). Histological analysis of hematoxylin and eosin (H&E)-stained intestinal sections further showed significantly more goblet cells in the BA group **(Figure S5A)**. Furthermore, we examined the expression of relevant genes and found significant differences between the BA and ND groups (**Figure 2C**). Specifically, goblet cell differentiation factor *Gfi1b* (P = 8.44e-02), and mucin production genes *Agr2* (P = 4.56e-58) and *Muc2.1* (P =1.67e-04) were upregulated in the BA group compared to the ND group (**Figure 2D**). In contrast, genes known to induce EMT ^30, 31^, such as *Snai1a* (P = 5.00e-04), *Snai1b* (P = 2.20e-05), and *Zeb1b* (P = 2.07e-19) showed significantly increased expression in the ND group. These results collectively indicate that dietary bile acid regulates the expression of genes involved in epithelial cell differentiation, thereby promoting differentiation toward goblet cells while downregulating EMT.

**Figure 2.**
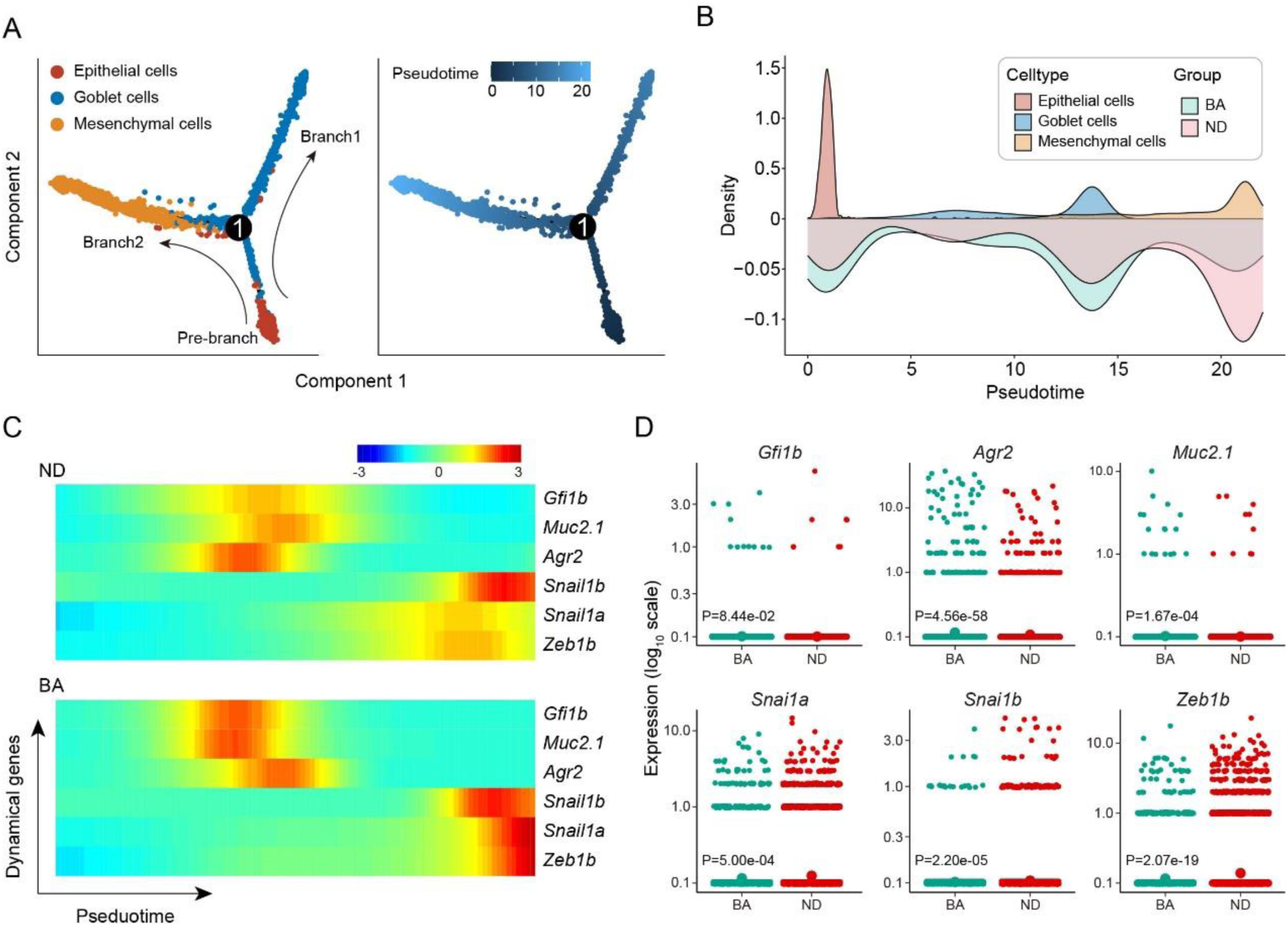
Pseudotime analysis reveals increased goblet cell differentiation in the BA group. **(A)** Pseudotime analysis of the intestinal epithelial-related cells. Cells are colored by cell types and pseudotime, respectively. **(B)** Cell type composition and pseudotime distribution in the BA and ND groups. **(C)** Expression patterns of representative genes associated with goblet cell differentiation and epithelial-mesenchymal transition in the BA and ND groups. The color intensity indicates the relative expression levels of each gene. **(D)** Comparison of the representative gene expression between the BA and ND groups. ND, normal diet; BA, bile acid.

### Pathway enrichment in the BA group supports phenotypic improvements

In addition to the changes in cell abundance, dietary bile acids markedly influenced the functional pathways across multiple cell types. We performed KEGG pathway enrichment analyses to identify the major biological processes affected in the BA group compared with the ND group (**Figure 3A**). Significant enrichment of ribosome, oxidative phosphorylation, and protein processing in endoplasmic reticulum pathways were observed in the BA group. This enrichment in the goblet cells and macrophages suggests a functionally activated state, characterized by heightened activity in protein synthesis, energy metabolism, and secretory functions. We next examined the expression of functional genes and found significant differences between the BA and ND groups (**Figure 3B, Table S2)**. In goblet cells, the BA group exhibited largely increased expression of mucin genes *Muc2.1* (avg.log2FC = 1.89) and *Agr2* (avg.log2FC = 1.38), consistent with results from the pseudotime analysis. Several tight junction protein genes, including *Tjp1b* (avg.log2FC = 0.40), *Oclna* (avg.log2FC = 0.40), *Cldn12* (avg.log2FC = 0.99), *Cldn15a* (avg.log2FC = 0.74), also exhibited significantly increased expression in the BA group. Furthermore, significant enrichment of the tight junction pathway was observed in the BA group, indicating enhanced intestinal barrier function (**Figure 3A**). In macrophages, dietary bile acid supplementation upregulated the expression of several cytokine genes, inducing an altered immune response in the BA group. Functional pathway analysis in epithelial cells revealed significant enrichment of metabolism pathways in the BA group, such as fatty acid degradation and retinol metabolism. We also observed significantly increased expression of several metabolism-related genes, including *Slc15a1b* (avg.log2FC = 1.27), *Fabp2* (avg.log2FC = 0.93), *Alpi.2* (avg.log2FC = 1.65), and *Anpepa* (avg.log2FC = 0.36), which are known to be involved in nutrient metabolism and transport ^32–35^. Consistent with these epithelial transcriptional changes, fish in the BA group also showed a larger intestinal lumen area and more numerous and longer villi **(Fig. S5B–D)**. Additionally, VSMC in the BA group exhibited enrichment of pathway cytoskeleton in muscle cells and motor proteins. These changes may be associated with dynamic vascular regulation to support the increased metabolic activity. Together, these findings pointed toward an active cellular response to dietary bile acids, which may underlie the improved phenotype observed in the BA group.

**Figure 3.**
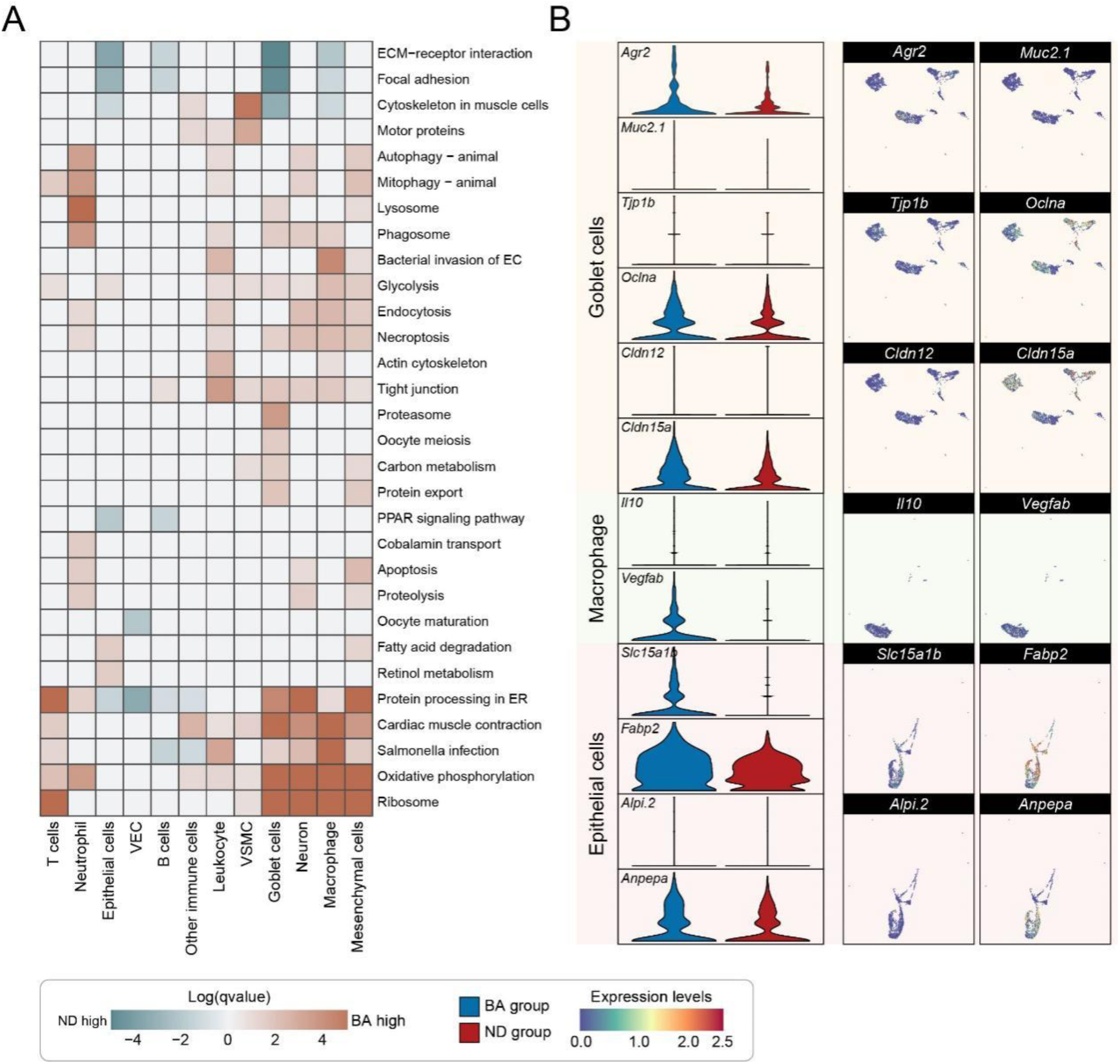
Functional pathway enrichment in the BA group is consistent with observed phenotypic improvements. **(A)** KEGG pathway enrichment analysis for each cell type in the BA group compared with the ND group. The color intensity indicates the log-transformed q-values from the enrichment analysis. **(B)** Left: comparison of the representative gene expression between the BA and ND groups. Right: expression levels of representative genes in the BA and ND groups. The color intensity indicates the expression levels of the genes. ND, normal diet; BA, bile acid; VEC, vascular endothelial cells; VSMC, vascular smooth muscle cells.

### BA group exhibits significantly upregulated IGF and VEGF signaling

To further identify signaling networks associated with the changed expression patterns in the BA group, we explored the cell-cell communication using the CellChat tool ^36^. Notably, goblet cells of the BA group exhibited the highest levels of both incoming and outgoing interaction strength, highlighting their pivotal role in coordinating intestinal physiological activities (**Figure 4A**). We next identified the differential signaling pathways between the BA and ND groups, and focused on those upregulated in the BA group. Specifically, VEGF, IGF and MPZ signaling pathways were significantly enriched in the BA group (**Figure 4B**). Since no corresponding ligands were detected for the MPZ pathway, it was excluded from subsequent analyses. The IGF signaling pathway was mediated by leukocytes expressing the ligand *Igf2b* and multiple cell types expressing the receptor *Igf2r*, including goblet cells, macrophages, and B cells (**Figures 4C, S6)**. *Igf2* has been reported to play pivotal roles in cell growth, proliferation, and differentiation ^37, 38^. Accordingly, the enriched IGF pathway in the BA group may explain the observed alterations, including enhanced differentiation of epithelial cells into goblet cells and upregulated expression of mucin genes. For macrophages, *Igf2* has been shown to train maturing macrophages into anti-inflammatory M2 phenotype by preprogramming them to commit oxidative phosphorylation ^39^. Consistently, we found that macrophages in the BA group exhibited both upregulation of the IGF signaling pathway and significant enrichment of oxidative phosphorylation. The expression of the anti-inflammatory cytokine *Il10* also significantly increased in macrophages of the BA group (**Figure 3B**), further supporting an enhanced anti-inflammatory response. The VEGF signaling network, in which endothelial cells serve as the only receivers, plays a critical role in angiogenesis and vasculogenesis (**Figure 4C**). The enrichment of the VEGF pathway in the BA group likely represents an adaptation to the altered nutritional and metabolic demands of epithelial and immune cells, which exhibited increased expression of various functional proteins. In addition to these enriched signaling pathways, several other ligand-receptor pairs were significantly upregulated in the BA group. For example, enhanced *Btc*-*Egfra* signaling between epithelial cells and goblet cells was observed, which have been reported to be closely associated with goblet cell proliferation and intestinal barrier function ^40–42^. These results indicate that dietary bile acids significantly influenced the intercellular signaling pathways, which mediated the functional changes in intestinal cells, notably goblet cells and macrophages.

**Figure 4.**
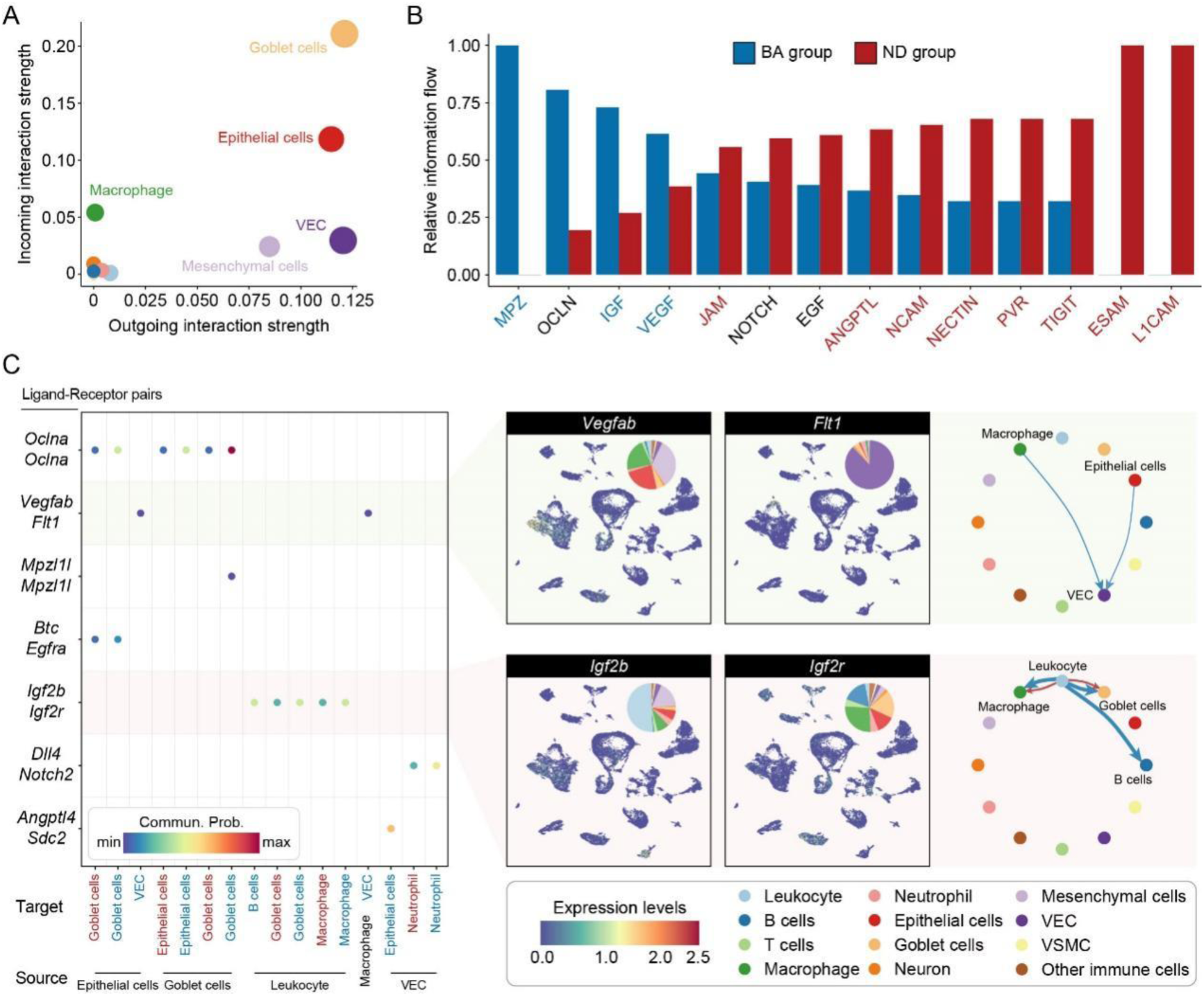
Dietary bile acids induce upregulation of IGF and VEGF signaling pathways. **(A)** CellChat revealed that goblet cells display a particularly high incoming and outgoing interaction strength in the BA group. **(B)** Comparison of the overall information flow of signaling pathways between BA and ND groups. The signaling pathways colored blue are significantly enriched in the BA group, and those colored red are significantly enriched in the ND group. **(C)** Left: dot plots showing the up-regulated signaling ligand-receptor pairs in the BA group, with VEGF and IGF signaling highlighted in green and red, respectively. The color intensity indicates the communication probability between the source cells (expressing ligands) and the target cells (expressing receptors). Middle: UMAP plots showing the expression levels of the ligand-receptor genes in the BA and ND groups. The color intensity indicates the expression levels of the genes. Accompanying pie charts display the relative proportions of different cell types expressing the corresponding gene. Right: cell-cell communication networks of the VEGF and IGF signaling pathways. Node colors align with cell types shown in (A). Edge colors denote cell-cell communications from the BA group (blue) or ND group (red), and edge weights are proportional to the interaction strength. ND, normal diet; BA, bile acid; VEC, vascular endothelial cells; VSMC, vascular smooth muscle cells.

### FXR and NR4A1 activation modulates IGF signaling and tight junction function

Next, we investigated the activation of bile acid receptors in the BA group, aiming to identify the specific receptors involved in the observed functional signaling changes. It is well established that bile acids exert their physiological functions by activating a series of canonical and non-canonical receptors, most notably FXR (Farnesoid X Receptor) and TGR5 (GPBAR1, G Protein-Coupled Bile Acid Receptor 1) ^18, 43^. In addition, owing to their steroid backbone, bile acids have also been reported to interact with steroid receptors such as the androgen receptor (AR) ^44^. We screened gene expression of reported bile acid receptors, including FXR, TGR5, PXR (Pregnane X Receptor), VDR (Vitamin D Receptor), S1PR2 (Sphingosine-1-Phosphate Receptor 2), and RORC (RAR Related Orphan Receptor C), as well as other steroid receptors such as AR and NR4A1 (**Figure 5A**). It was observed that all receptor genes examined, except for PXR and AR, were expressed in various cell types, with FXR and NR4A1 showing particularly high expression levels (**Figure 5B**). We further compared the receptor activation between the BA and ND groups. Focusing on goblet cells, we identified significantly higher FXR (P = 4.01e-06) and NR4A1 (P = 4.36e-2) module scores in the BA group (**Figure 5C, Table S3)**. These results suggest potential involvement of FXR and NR4A1 in influencing the functional changes in goblet cells. The marked activation of NR4A1 in goblet cells points to a previously unrecognized non-canonical sensing mechanism in the fish intestinal epithelium.

**Figure 5.**
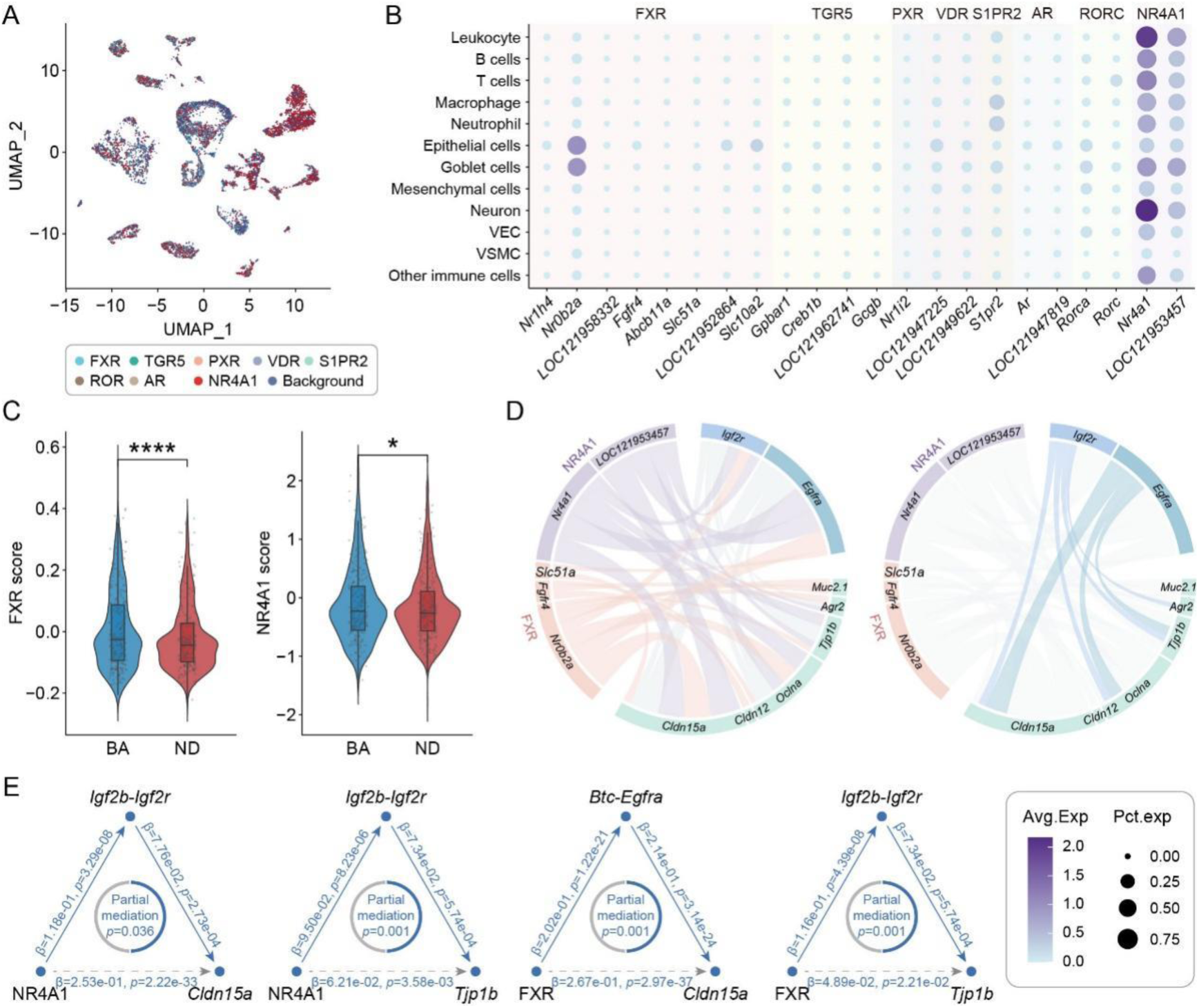
Activation of bile acid receptors FXR and NR4A1 regulates downstream signaling pathways and associated cellular functions. (A) UMAP plots showing the expression levels of the bile acid receptors in the BA group. Colors represent different receptor genes, while blue indicates the background corresponding to the absence of receptor expression. **(B)** Expression levels of receptor genes across different cell types in the BA group. The color intensity indicates the relative expression levels of each receptor gene, while the size of the dots encodes the percentage of cells expressing that gene. **(C)** Comparison of FXR and NR4A1 module scores in goblet cells between the BA and ND groups. *p<0.05, ****p<0.0001. **(D)** Left: correlations of FXR- and NR4A1-related gene expression and that of signaling genes (*Igf2r* and *Egfra*) and barrier-related genes in goblet cells. Right: correlations of signaling gene expression (*Igf2r* and *Egfra*) and barrier-related gene expression in goblet cells. Only significant positive correlations are shown. **(E)** Mediation analysis of FXR and NR4A1 receptors, IGF and EGFR signaling pathway genes, and barrier-related genes. ND, normal diet; BA, bile acid.

To gain further insights into the receptor effects, we next explored the associations between receptor expression, downstream signaling pathways, and functional genes. In goblet cells, the expression of FXR- and NR4A1-related genes showed significantly positive correlations with the signaling genes *Igf2r* and *Egfra*, which were previously shown as upregulated in the BA group (**Figure 5D, Table S4)**. Additionally, significant positive correlations were observed between selected receptor-associated or signaling genes and barrier-related genes, including *Muc2.1, Agr2, Tjp1b, Oclna, Cldn12, Cldn15a*. We subsequently performed mediation analysis to investigate whether the effects of receptor activation on goblet cell barrier function are mediated through the signaling pathways. As expected, *Igf2r* and *Egfra* were found to significantly mediate the association between FXR and NR4A1 activation and the expression of barrier-related genes (**Figure 5E, Table S5)**. Taken together, our findings support a model in which dietary bile acids may activate receptors FXR and NR4A1 to influence IGF and EGFR signaling and enhance barrier junction function in goblet cells.

### NR4A1 and FXR knockdown reduces IGF- and barrier-related gene expression

To validate the above findings, we next employed small interfering RNA (siRNA)-mediated knockdown to selectively suppress the expression of NR4A1 and *Nr1h4* (encoding FXR). Quantitative real-time PCR (qPCR) analysis confirmed a significant reduction in *Nr4a1* expression following siRNA treatment (log2FC = −1.66, P = 0.027), indicating successful gene silencing **(Figure S7, Table S6)**. We then compared the expression of IGF signaling genes and barrier-related genes between the NR4A1 knockdown group and the control group. Consistent with the mediation results, *Nr4a1* knockdown significantly reduced *Igf2r* expression (log2FC = −0.87, P = 0.0058). In addition, the expression of epithelial barrier-associated genes, including *Cldn15* (log2FC = −1.63, P = 0.0039) and *Muc2* (log2FC = −0.98, P = 0.032), was significantly downregulated. *Tjp1* expression was also reduced (log2FC = −0.30, P = 0.12), although the change was not statistically significant. Similarly, siRNA targeting FXR resulted in a reduction in *Nr1h4* expression (log2FC = −0.95, P = 0.102), although this change did not reach statistical significance. Notably, *Igf2r* expression was significantly downregulated (log2FC = −0.39, P = 0.040), whereas *Egfr* expression exhibited a slight but nonsignificant decrease (log2FC = −0.13, P = 0.59). Furthermore, significant reductions were observed in the expression of epithelial barrier-associated genes, including *Cldn15* (log2FC = −1.59, P = 0.0014), *Muc2* (log2FC = −0.77, P = 0.045), and *Agr2* (log2FC = −2.22, P = 0.0006). Collectively, these findings provide further support for the potential involvement of NR4A1 and FXR in the regulation of IGF signaling, thereby improving intestinal barrier function.

## Discussion

Previous studies have linked dietary bile acid supplementation to improved feed utilization and a less inflammatory intestinal phenotype, but the intestinal cell populations involved remain unclear. In this study, we used single-cell transcriptomics to construct a comprehensive cellular atlas of the intestinal response to bile acid supplementation in juvenile *P. leopardus*. Rather than inducing isolated changes in a single cell type, we found that dietary bile acids orchestrate a holistic, system-wide remodeling across the epithelial, immune, and vascular landscapes (**Figure 6**). Goblet cells became more abundant and showed higher expression of mucin- and epithelial junction-related genes, consistent with enhanced barrier function. Absorptive epithelial cells showed enrichment of fatty acid degradation and retinol metabolism pathways, alongside increased nutrient transporter expression, suggesting enhanced nutrient handling. Meanwhile, regulatory T cells increased in relative abundance, while macrophages showed higher Il10 expression and enrichment of oxidative phosphorylation, indicating a shift towards an anti-inflammatory state. Concurrently, endothelial and smooth muscle cells were reprogrammed via VEGF signaling to provide adaptive vascular support for heightened metabolic demands. Further analyses revealed a previously unrecognized regulatory mechanism whereby bile acids activate both the non-canonical nuclear receptor NR4A1 and the canonical bile acid receptor FXR in goblet cells. These receptors upregulate the expression of Igf2R, thereby promoting the expression of downstream mucin and tight junction-related genes. Gene knockdown experiments provided functional support for the involvement of FXR and NR4A1 in these downstream signaling responses. Together, these findings connect dietary bile acids to changes in intestinal barrier, metabolic and immune programmes and identify a receptor-linked pathway contributing to barrier regulation.

**Figure 6.**
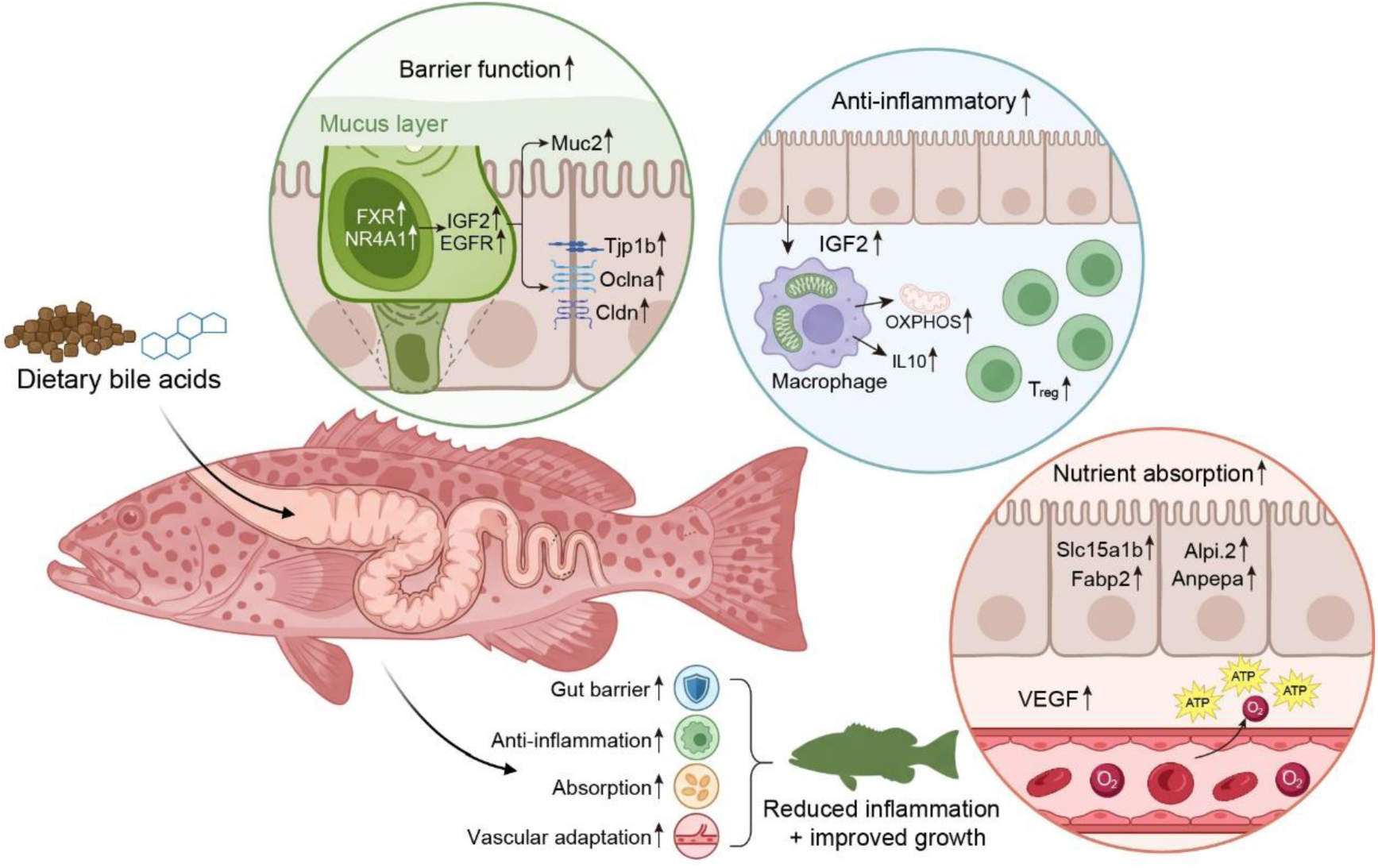
Summary of intestinal response to dietary bile acid supplementation in *P. leopardus*. Dietary bile acids were associated with changes in three aspects of intestinal function. **Barrier function:** In the proposed pathway, bile acids activate FXR and NR4A1, which may enhance IGF and EGFR signaling and promote the expression of mucin- and junction-related genes in goblet cells. **Immune regulation:** Regulatory T cells increased, while macrophages showed higher Il10 expression and oxidative phosphorylation. **Nutrient processing:** Epithelial cells showed higher expression of nutrient-processing and transport genes, while upregulated VEGF signaling may promote vascular supply to meet increased metabolic demands. Created with BioRender.com.

Dietary bile acid supplementation markedly improved intestinal barrier function. Single-cell transcriptomics revealed an increased abundance of goblet cells, consistent with histological observations. Pseudotime analysis suggested enhanced differentiation towards the goblet cell lineage, providing a potential explanation for this increase. Goblet cells also showed higher expression of *Muc2.1*, *Agr2* and several epithelial junction genes, together with enrichment of pathways involved in endoplasmic reticulum protein processing. *Muc2* forms the structural basis of the intestinal mucus layer^45^, whereas *Agr2* supports mucin processing within goblet cells^46, 47^. These results indicate that bile acid supplementation was associated with both an expansion of the goblet cell population and increased expression of genes involved in barrier maintenance. These findings extend earlier tissue-level studies reporting more goblet cells and higher whole-tissue expression of *Muc2* and tight junction genes after bile acid supplementation^9, 48–50^. Our analysis further identified IGF signaling as a potential link between dietary bile acid supplementation and the observed cellular and transcriptional changes. Previous studies have implicated IGF signaling in goblet cell maintenance^51–53^, *Muc2* expression and intestinal barrier repair^54, 55^. In experimental colitis, IGF2-containing extracellular vesicles helped preserve goblet cells and restore barrier integrity, with both effects diminished when IGF2 was depleted from the vesicles^56^. Recombinant IGF2 has also been reported to support colonic stemness and tight junction integrity through an IGF2R associated mechanism^57^. Our findings place this signaling in the context of dietary bile acid supplementation and suggest that IGF-associated pathway may contribute to the observed enhancement of the intestinal barrier.

A major conceptual advance of our study is the identification of NR4A1 and FXR as upstream mediators that couple bile acid sensing to the IGF2R–barrier cascade in goblet cells. FXR and NR4A1 emerged as candidate mediators of the goblet cell response to dietary bile acids. FXR and NR4A1 module scores were higher in goblet cells after supplementation. The expression of selected receptor-related genes was positively correlated with that of *Igf2r* and barrier-related genes. Mediation analysis further suggested that IGF signaling may link receptor-associated changes to barrier gene expression. Consistently, siRNA targeting FXR or NR4A1 reduced *Igf2r* and several barrier-related transcripts. Together, these findings establish a novel FXR/NR4A1-IGF2R-barrier gene regulatory axis. FXR is a canonical bile acid receptor with a documented role in intestinal barrier protection. Previous studies in mice have shown that FXR agonists improve intestinal barrier function by preserving goblet cells and promoting the expression of mucus- and tight junction-associated proteins^58, 59^. Similar barrier-protective effects associated with FXR activation have also been reported in fish^60^. FXR has also been implicated in IGF signaling, with dietary bile acids enhancing FXR binding to the IGF2 promoter, alongside increased IGF2 expression^61^. These observations provide further support for the proposed FXR-IGF-barrier gene regulatory axis. In contrast, the role of the orphan nuclear receptor NR4A1 in bile acid-mediated epithelial barrier regulation was previously unknown. While a recent landmark study in mammals identified NR4A1 as a non-canonical sensor for bacterial bile acid metabolites (isoalloLCA) that modulates regulatory T cell differentiation ^25^, its function in non-immune intestinal epithelial lineages had not been explored. Although scattered studies noted parallel changes in NR4A1 expression and tight junction proteins or IGF2 in other contexts^62–64^, our study is the first to demonstrate that dietary bile acids activate NR4A1 in intestinal goblet cells to directly regulate Igf2R expression and fortify the mucosal barrier. This discovery expands the functional repertoire of NR4A1 from immune modulation to epithelial barrier maintenance and reveals an evolutionary conserved or teleost-adapted mechanism of bile acid signaling.

Dietary bile acid supplementation also enhanced intestinal digestive and absorptive capacity in *P. leopardus* through a coordinated epithelial-vascular adaptation. Histological analysis showed more numerous and longer intestinal villi, together with an increased luminal area, in supplemented fish **(Fig. S5)**. Consistent with these morphological changes, single-cell analysis revealed enrichment of fatty acid degradation and retinol metabolism pathways in epithelial cells, alongside increased expression of nutrient-processing genes, including *Fabp2*, *Slc15a1b*, *Alpi.2* and *Anpepa*. Additionally, we revealed that this heightened epithelial metabolic activity is supported by concurrent vascular remodeling, characterized by VSMC expansion and upregulated VEGF signaling. An earlier feeding trial in the same species found that bile acid supplementation improved feed utilization, increased intestinal digestive enzyme activity and elevated whole-intestine *Fabp2* expression^7^. Our findings connect these tissue-level observations with epithelial and vascular transcriptional changes, suggesting that enhanced nutrient transport coupled with increased microvascular perfusion may together explain the improved feed utilization and growth performance.

Dietary bile acid supplementation shifted the intestinal immune profile of *P. leopardus* towards an anti-inflammatory state. The relative abundance of regulatory T cells increased in supplemented fish, while macrophages showed higher *Il10* expression and enrichment of oxidative phosphorylation. Specific bile acid metabolites have been shown to promote regulatory T cell differentiation in mice^25^. IGF2 has also been shown to programme maturing macrophages towards oxidative phosphorylation-dependent anti-inflammatory properties^39^. Consistent with this mechanism, our cell-cell communication analysis predicted stronger IGF signaling between Igf2b-expressing leukocytes and Igf2r-expressing macrophages after supplementation. Together, these findings suggest that changes in T cell composition and IGF-associated macrophage metabolism may contribute to a more anti-inflammatory intestinal immune environment.

Several limitations of this study should be acknowledged. The single-cell RNA sequencing analysis was based on only two fish per group, limiting the assessment of interindividual variability. Pseudotime, cell-cell communication, and mediation analyses provide insights into potential regulatory relationships, but cannot conclusively establish cell fate transitions or causal signaling interactions. In particular, receptor knockdown was performed in a human cell line rather than in intestinal cells from *P. leopardus*. Although these experiments provide partial support for the proposed FXR/NR4A1-IGF-barrier gene regulatory pathway, its operation in the fish intestine remains to be tested directly. Future studies combining intestinal receptor perturbation with measurements of barrier permeability, nutrient uptake and immune function will be needed to establish the physiological relevance of these cellular changes.

Together, our findings provide a holistic, single-cell resolution blueprint of the intestinal response to dietary bile acid supplementation in *P. leopardus*, demonstrating how multi-lineage reprogramming across barrier, metabolic, immune, and vascular compartments synergizes to promote gut health. We further identify a novel regulatory mechanism linking the bile acid receptors NR4A1 and FXR to IGF2R signaling and mucosal barrier fortification. These findings advance our understanding of the cellular and molecular mechanisms underlying the beneficial effects of dietary bile acids in fish. From a broader perspective, deciphering these molecular targets provides a theoretical foundation for the rational design of green, antibiotic-free functional feeds, holding great promise for advancing sustainable and healthy aquaculture.

## Methods

### Rearing management

Juvenile leopard coral grouper (Plectropomus leopardus) used in the experiment were purchased from Mingbo Aquatic Co., Ltd. in Laizhou, Shandong, China, and the rearing trial was conducted at the same facility. Prior to the experiment, the fish were acclimatized for 7 days with a commercial diet. Four-month-old juvenile fish with intact body surface, uniform size, and an average initial body weight of 3.91 ± 0.06 g were selected and randomly divided into two groups: a normal diet (ND) group (n = 2) and a group fed a diet supplemented with 0.3% bile acids (BA) (n = 2). The bile acid preparation contained 32.5% hyodeoxycholic acid, 22.5% chenodeoxycholic acid, 5.0% hyocholic acid, and 40.0% ash by weight. Fish were reared in an indoor flow-through seawater system. Each group was fed twice daily (08:00 and 15:30) to apparent satiation for 8 weeks, 7 days per week. Feed consumption and mortality were recorded throughout the experimental period. Following an 8-week feeding trial, intestinal tissues were collected and subjected to scRNA-seq analysis.

### Single-cell RNA sequencing

Fresh intestinal tissues (∼3 cm) were collected under a laminar flow hood after fish were immersed in sterile water for 15 min. Adipose and mesenteric tissues were removed, and the lumen was gently flushed with cold 1× PBS. The intestine was minced into 1–2 mm³ fragments, transferred to a 1.5 mL tube with 1 mL ice-cold PBS, and centrifuged (300 × g, 5 min, 4°C). After two washes with 0.08% BSA-DPBS, 1 mL enzymatic dissociation solution containing 5 μL RNase inhibitor (40 U/μL) was added. The tissue was digested at 37°C for 30–60 min with gentle inversion every 5 min. The cell suspension was centrifuged, washed with 0.08% BSA-DPBS, and filtered through a pre-wetted 40 μm strainer. The filtrate was treated with 5 μL DNase I for 15 min, centrifuged, and resuspended in 400 μL ice-cold DPBS to obtain a single-cell suspension. Cell viability (>80%) and concentration were assessed by trypan blue exclusion, and samples were adjusted to 500–1200 cells/μL.

Single-cell suspensions were loaded onto the 10× Genomics Chromium™ Controller to generate Gel Beads-in-Emulsion (GEMs). Reverse transcription, GEM clean-up, cDNA amplification, and library construction were performed following the manufacturer’s protocol (10× Genomics Single Cell 3′ Reagent Kits v3.1). Libraries were quantified using Qubit and sequenced on an Illumina NovaSeq 6000 platform with 150 bp paired-end reads (∼50,384– 95,316 reads per cell).

### scRNA-seq data processing

scRNA-seq data were aligned and quantified using the 10x Genomics Cell Ranger software (version 7.0.0) against the *P. leopardus* reference genome (GCA_008729295.2). Seurat package (version 4.3.0) was used to perform integrated analyses of single cells. Low-quality cells were filtered based on the following criteria: cells with fewer than 200 detected genes, cells with over 30% of transcripts mapped to mitochondrial genes, and cells with total UMI counts exceeding the 99th percentile of the distribution across all cells, which were considered potential doublets or multiplets. Genes expressed in fewer than 3 cells were excluded from downstream analysis. Gene expression matrices were normalized and variance-stabilized using the SCTransform (SCT) method, which corrects for sequencing depth and technical noise while preserving biological variation. Data were then integrated across samples using batch-correction methods to minimize technical variation. Principal component analysis (PCA) was performed for dimensionality reduction, followed by graph-based clustering to identify transcriptionally distinct cell populations. Uniform Manifold Approximation and Projection (UMAP) was applied for visualization. Cluster marker genes were identified by comparing each cluster with all other cells using a Wilcoxon rank-sum test in Seurat. Genes with FDR ≤ 0.05 and |log2FC| ≥ 0.25 were considered candidate markers for cell-type annotation. Cell types were annotated using SingleR software in combination with the Human Primary Cell Atlas Data/Mouse RNAseq Data database. After the cell types are defined, the cell numbers and cell ratios of different cell types in each sample are counted.

### Differential expression analysis

Differentially expressed genes (DEGs) between the BA and ND groups were identified for each cell type using the FindMarkers function in Seurat. Differential expression was tested at the cell level. The parameters were set as follows: test.use = “wilcox”, min.pct = 0.1, and logfc.threshold = 0.25. P-values were adjusted for multiple testing using the Bonferroni correction, and genes with an adjusted p-value < 0.2 were considered significantly differentially expressed.

### Cell perturbation analysis

The cell types in responding to dietary bile acid treatment were assessed using the Augur tool (version 1.0.3)^65^. The analysis was performed with the parameters n_subsamples = 50 and subsample_size = 50. Augur outputs area under the curve (AUC) scores, which quantify the extent to which transcriptional profiles can discriminate between treatment and control conditions. Cell types with higher AUC values were considered more strongly perturbed by bile acid exposure.

### Pseudotime analysis

Pseudotime analysis was conducted using Monocle2 (version 2.30.1) to model the dynamic transcriptional characteristics of intestinal epithelial cells in response to dietary bile acid treatment^66^. The workflow included the following key functions and parameters: newCellDataSet, estimateSizeFactors, estimateDispersions, detectGenes (min_expr = 0.1), differentialGeneTest (significance level q < 0.01), setOrderingFilter, reduceDimension (method = “DDRTree”, max_components = 2), and orderCells. Cell trajectories were subsequently visualized using the plot_cell_trajectory function.

### Gene enrichment analysis

Differentially expressed genes identified for each cell type in the BA group, relative to the ND group, were subjected to KEGG pathway enrichment analysis. The analysis was conducted using the enrichKEGG function from the clusterProfiler R package (version 4.10.1). Taking all genes/transcripts as the background list and the target gene set as the candidate list, Fisher’s exact test was used to calculate whether the function set was significantly enriched in the target gene list, and the p-value was calculated, which was corrected by the Benjamini-Hochberg method. Enriched pathways with a q-value < 0.2 were considered statistically significant.

### Cell–cell communication analysis

Cell–cell communication networks were inferred using CellChat tool (version 2.2.0) based on literature-supported ligand–receptor interactions^36^. Since the CellChatDB does not provide a database for *P. leopardus*, the zebrafish (Danio rerio) database was used as a substitute. To facilitate this, *P. leopardus* genes were mapped to their zebrafish orthologs using BLASTP, with only those exhibiting >50% sequence identity (pident > 50) retained for downstream analyses. Communication networks were first constructed independently for cells from the BA and ND groups. Subsequently, the rankNet function was applied to visualize significantly altered signaling pathways in the BA group relative to the ND group, while the netVisual_bubble function was used to depict significantly changed ligand-receptor pairs.

### Receptor-related analysis

Bile acid receptor activity was assessed using the AddModuleScore function in Seurat package to calculate module scores for predefined receptor gene sets. The resulting scores reflected the relative activation levels of each receptor. By comparing receptor module scores between the BA and ND groups, receptors upregulated in the BA group were identified. Spearman correlation analysis was conducted to evaluate associations between receptor genes, key signaling genes from the cell–cell communication network, and downstream functional genes in target cells. For cases in which receptor genes, signaling genes, and functional genes displayed significant pairwise correlations (p-value < 0.05), mediation analysis was conducted using the mediation R package (version 4.5.0). A p-value < 0.05 was considered evidence that the signaling gene significantly mediated the association between receptor activation and downstream functional gene expression.

### Cell culture and siRNA interference

HCT 116 cells were seeded at the cell density of 5 × 104 cells/mL in T75 flask (Beijing Solebo Technology Co., Beijing, China), incubated at 37 °C in a humidified 5% CO_2_-enriched incubator. 24 h after seeding, RNAi treatment was done as suggested by the protocol of Life Technologies. For transfection, the riboFECTTM CP Transfection Kit (Code No. C10511-05, Guangzhou RuiBo Biotechnology Co., Guangzhou, China) was utilized, and specific siRNAs targeting the *Nr4a1* and *Nr1h4* genes were designed and synthesized by Sangon Bioengineering (Qingdao, China). Flask containing spent medium was decanted and the cells were washed with 1× phosphate-buffered saline (PBS) (Nacalai Tesque, Kyoto, Japan). The transfection medium was added into the flask, incubated at 37 °C in a humidified 5% CO_2_-enriched incubator for 48 h before harvesting. After 24 h of incubation, the transfection efficiency of siRNA was evaluated using an electron fluorescence microscope (Code No.: IX73P1F, OLYMPUS, Tokyo, Japan) with transfected Cy3-siRNA serving as the control group. After 48 h, cells from each transfection site were collected using TRIzol, and cellular RNA was extracted and reverse transcribed into cDNA. The level of gene silencing by each siRNA was quantified via qPCR, with NC-siRNA used as the control.

### Quantitative polymerase chain reaction

Reverse transcription was performed on 1 μg of total RNA using the TaKaRa PrimeScript RT Reagent Kit (Perfect Real Time). Specific primers for the quantitative detection of genes were designed using the NCBI website and synthesized by Sangon Biotech (Shanghai) Co.,Ltd. Quantitative PCR was conducted using the SYBR Premix Ex Taq (Tli RNaseH Plus) from TAKARA in a 20 μL reaction volume. Each reaction included 10 μL of SYBR Green mix, 0.4 μL of each primer (10 μmol L−1),2 μL of cDNA, and 7.2 μL of nuclease-free water. The qPCR amplification involved an initial denaturation at 95°C for 10 min, followed by 40 cycles of 95°C for 15 s and 60°C for 1 min. β-actin served as the internal reference gene, and relative gene expression was calculated using the 2−ΔΔCt method. This normalization corrects for sample-to-sample variations in cDNA input, PCR efficiency, and other variables. Data were analyzed by t-test using GraphPad Prism (version 10.1.2.324), with P value less than 0.05 considered statistically significant.

### Statistical analysis

Statistical analyses were conducted using R (version 4.3.2). Unless stated otherwise, the two-sided Wilcoxon rank-sum test was used for statistical comparisons. A p-value < 0.05 was considered statistically significant.

## Data availability

The processed single-cell RNA-sequencing data generated in this study have been submitted to the Open Archive for Miscellaneous Data (OMIX), China National Center for Bioinformation, under accession number OMIX022655. Additional data supporting the findings of this study are available from the corresponding author upon reasonable request.

## Code Availability

No new software or computational algorithms were developed for this study. Data analyses were performed using publicly available software and R packages as described in the Methods. The analysis scripts are available from the corresponding author upon reasonable request.

## Acknowledgments

Numerical computations were performed on the Hefei Advanced Computing Center. Schematic diagrams were generated by BioRender.com. This work was supported by the Foundation of the State Key Laboratory of Mariculture Biobreeding and Sustainable Goods (grant no. BRESG202301).

## References

1. Ciji, A., and Akhtar, M.S. (2021). Stress management in aquaculture: a review of dietary interventions. Rev Aquacult 13, 2190–2247. 10.1111/raq.12565

2. Dawood, M.A.O. (2021). Nutritional immunity of fish intestines: important insights for sustainable aquaculture. Rev Aquacult 13, 642–663. 10.1111/raq.12492

3. Lulijwa, R., Rupia, E.J., and Alfaro, A.C. (2020). Antibiotic use in aquaculture, policies and regulation, health and environmental risks: a review of the top 15 major producers. Rev Aquacult 12, 640–663. 10.1111/raq.12344

4. Fages, A., Luxey, M., Ronco, F., Huyghe, C.E.T., Fischer, S., Viktorin, G., Menon, P.N.K., Indermaur, A., Salzburger, W., and Tschopp, P. (2026). Adaptive cellular evolution in the intestine of hyperdiverse cichlid fishes. Nature 655, 401–408. 10.1038/s41586-026-10494-8

5. Romano, N., Kumar, V., Yang, G., Kajbaf, K., Rubio, M.B., Overturf, K., Brezas, A., and Hardy, R. (2020). Bile acid metabolism in fish: disturbances caused by fishmeal alternatives and some mitigating effects from dietary bile inclusions. Rev Aquacult 12, 1792–1817. 10.1111/raq.12410

6. Wang, L., Sagada, G., Wang, C.Y., Liu, R.C., Li, Q., Zhang, C., and Yan, Y.Z. (2023). Exogenous bile acids regulate energy metabolism and improve the health condition of farmed fish. Aquaculture 562. 10.1016/j.aquaculture.2022.738852

7. Gao, Y.J., Yao, Y.F., Huang, J., Sun, Y.J., Wu, Q.J., Guo, D.Q., and Wang, S.P. (2023). Effect of dietary bile acids supplementation on growth performance, feed utilization, intestinal digestive enzyme activity and fatty acid transporters gene expression in juvenile leopard coral grouper (*Plectropomus leopardus*). Front Mar Sci 10. 10.3389/fmars.2023.1171344

8. Yin, P., Xie, S.W., Zhuang, Z.X., He, X.S., Tang, X.P., Tian, L.X., Liu, Y.J., and Niu, J. (2021). Dietary supplementation of bile acid attenuate adverse effects of high-fat diet on growth performance, antioxidant ability, lipid accumulation and intestinal health in juvenile largemouth bass (*Micropterus salmoides*). Aquaculture 531. 10.1016/j.aquaculture.2020.735864

9. Wang, S.P., Zhang, L.T., Huang, J., Fu, Q.C., Guo, D.Q., and Gao, Y.J. (2025). Dietary bile acids alleviate dextran sulfate sodium-induced enteritis in juvenile leopard coral grouper (*Plectropomus leopardus*). Aquacult Rep 43. 10.1016/j.aqrep.2025.102876

10. Semova, I., Carten, J.D., Stombaugh, J., Mackey, L.C., Knight, R., Farber, S.A., and Rawls, J.F. (2012). Microbiota regulate intestinal absorption and metabolism of fatty acids in the zebrafish. Cell Host Microbe 12, 277–288. 10.1016/j.chom.2012.08.003

11. Gustafsson, J.K., and Johansson, M.E.V. (2022). The role of goblet cells and mucus in intestinal homeostasis. Nat Rev Gastroenterol Hepatol 19, 785–803. 10.1038/s41575-022-00675-x

12. Yin, B., Wang, X., Liu, Y., Fang, J., and Wang, W.X. (2025). How fish intestinal cells responded to dietary methylmercury exposure? A single-cell transcriptomic analysis. Environ Pollut 371, 125967. 10.1016/j.envpol.2025.125967

13. Zhang, Y.A., Salinas, I., Li, J., Parra, D., Bjork, S., Xu, Z., LaPatra, S.E., Bartholomew, J., and Sunyer, J.O. (2010). IgT, a primitive immunoglobulin class specialized in mucosal immunity. Nat Immunol 11, 827–835. 10.1038/ni.1913

14. Willms, R.J., Jones, L.O., Hocking, J.C., and Foley, E. (2022). A cell atlas of microbe-responsive processes in the zebrafish intestine. Cell Rep 38, 110311. 10.1016/j.celrep.2022.110311

15. Yu, J., Zhou, S., Shen, Z., Shi, A., Guo, H., He, J., Qin, B., and Wang, X. (2026). Single-cell transcriptomic analysis reveals the cellular heterogeneity and distinct responses of turbot (Scophthalmus maximus) gut to nitrate pollution. J Environ Sci (China) 163, 623–636. 10.1016/j.jes.2025.06.034

16. Wang, Y.C., Cao, Y., Pan, C., Zhou, Z., Yang, L., and Lusis, A.J. (2023). Intestinal cell type-specific communication networks underlie homeostasis and response to Western diet. J Exp Med 220. 10.1084/jem.20221437

17. Chen, M.L., Takeda, K., and Sundrud, M.S. (2019). Emerging roles of bile acids in mucosal immunity and inflammation. Mucosal Immunol 12, 851–861. 10.1038/s41385-019-0162-4

18. Zhang, H., Wen, J., Liu, X., Feng, Y.Q., Liu, X., and Ning, K. (2025). Microbial bile acid modifications: current understandings, key problems, and future perspectives. Sci China Life Sci 68, 3600–3616. 10.1007/s11427-025-3019-2

19. Lin, S., Wang, S., Wang, P., Tang, C., Wang, Z., Chen, L., Luo, G., Chen, H., Liu, Y., Feng, B., et al. (2023). Bile acids and their receptors in regulation of gut health and diseases. Prog Lipid Res 89, 101210. 10.1016/j.plipres.2022.101210

20. Perino, A., Demagny, H., Velazquez-Villegas, L., and Schoonjans, K. (2021). Molecular Physiology of Bile Acid Signaling in Health, Disease, and Aging. Physiol Rev 101, 683–731. 10.1152/physrev.00049.2019

21. Fuchs, C.D., and Trauner, M. (2022). Role of bile acids and their receptors in gastrointestinal and hepatic pathophysiology. Nat Rev Gastroenterol Hepatol 19, 432–450. 10.1038/s41575-021-00566-7

22. Hou, L., Wang, H., Yan, M., Cai, Y., Zheng, R., Ma, Y., Tang, W., and Jiang, W. (2024). Obeticholic acid attenuates the intestinal barrier disruption in a rat model of short bowel syndrome. Biochim Biophys Acta Mol Basis Dis 1870, 167221. 10.1016/j.bbadis.2024.167221

23. Sorrentino, G., Perino, A., Yildiz, E., El Alam, G., Bou Sleiman, M., Gioiello, A., Pellicciari, R., and Schoonjans, K. (2020). Bile Acids Signal via TGR5 to Activate Intestinal Stem Cells and Epithelial Regeneration. Gastroenterology 159, 956–968 e958. 10.1053/j.gastro.2020.05.067

24. Hang, S., Paik, D., Yao, L., Kim, E., Trinath, J., Lu, J., Ha, S., Nelson, B.N., Kelly, S.P., Wu, L., et al. (2019). Bile acid metabolites control T(H)17 and T(reg) cell differentiation. Nature 576, 143–148. 10.1038/s41586-019-1785-z

25. Li, W., Hang, S., Fang, Y., Bae, S., Zhang, Y., Zhang, M., Wang, G., McCurry, M.D., Bae, M., Paik, D., et al. (2021). A bacterial bile acid metabolite modulates T(reg) activity through the nuclear hormone receptor NR4A1. Cell Host Microbe 29, 1366–1377 e1369. 10.1016/j.chom.2021.07.013

26. Wen, J., Mercado, G.P., Volland, A., Doden, H.L., Lickwar, C.R., Crooks, T., Kakiyama, G., Kelly, C., Cocchiaro, J.L., Ridlon, J.M., et al. (2021). Fxr signaling and microbial metabolism of bile salts in the zebrafish intestine. Sci Adv 7. 10.1126/sciadv.abg1371

27. Zhang, L., Yu, X., Zheng, L., Zhang, Y., Li, Y., Fang, Q., Gao, R., Kang, B., Zhang, Q., Huang, J.Y., et al. (2018). Lineage tracking reveals dynamic relationships of T cells in colorectal cancer. Nature 564, 268–272. 10.1038/s41586-018-0694-x

28. Ricciardi, M., Zanotto, M., Malpeli, G., Bassi, G., Perbellini, O., Chilosi, M., Bifari, F., and Krampera, M. (2015). Epithelial-to-mesenchymal transition (EMT) induced by inflammatory priming elicits mesenchymal stromal cell-like immune-modulatory properties in cancer cells. Br J Cancer 112, 1067–1075. 10.1038/bjc.2015.29

29. Youssef, K.K., and Nieto, M.A. (2024). Epithelial-mesenchymal transition in tissue repair and degeneration. Nat Rev Mol Cell Biol 25, 720–739. 10.1038/s41580-024-00733-z

30. Saitoh, M. (2023). Transcriptional regulation of EMT transcription factors in cancer. Semin Cancer Biol 97, 21–29. 10.1016/j.semcancer.2023.10.001

31. Bao, Z., Zeng, W., Zhang, D., Wang, L., Deng, X., Lai, J., Li, J., Gong, J., and Xiang, G. (2022). SNAIL Induces EMT and Lung Metastasis of Tumours Secreting CXCL2 to Promote the Invasion of M2-Type Immunosuppressed Macrophages in Colorectal Cancer. Int J Biol Sci 18, 2867–2881. 10.7150/ijbs.66854

32. Parker, J.L., Deme, J.C., Lichtinger, S.M., Kuteyi, G., Biggin, P.C., Lea, S.M., and Newstead, S. (2024). Structural basis for antibiotic transport and inhibition in PepT2. Nat Commun 15, 8755. 10.1038/s41467-024-53096-6

33. Sun, Y., Huang, X., Zhang, Y., Bao, W., Lu, Z., Zhao, W., Rukeya, Y., He, P., Qi, J., Liu, S., et al. (2025). Enterococcus faecalis hijacks FABP2 to activate quorum-sensing signals and aggravate Crohn’s disease by inducing gut dysbiosis. Gut. 10.1136/gutjnl-2024-334604

34. Parlato, M., Charbit-Henrion, F., Pan, J., Romano, C., Duclaux-Loras, R., Le Du, M.H., Warner, N., Francalanci, P., Bruneau, J., Bras, M., et al. (2018). Human ALPI deficiency causes inflammatory bowel disease and highlights a key mechanism of gut homeostasis. EMBO Mol Med 10. 10.15252/emmm.201708483

35. Lv, W., Xie, H., Wu, S., Dong, J., Jia, Y., and Ying, H. (2024). Identification of key metabolism-related genes and pathways in spontaneous preterm birth: combining bioinformatic analysis and machine learning. Front Endocrinol (Lausanne) 15, 1440436. 10.3389/fendo.2024.1440436

36. Jin, S., Guerrero-Juarez, C.F., Zhang, L., Chang, I., Ramos, R., Kuan, C.H., Myung, P., Plikus, M.V., and Nie, Q. (2021). Inference and analysis of cell-cell communication using CellChat. Nat Commun 12, 1088. 10.1038/s41467-021-21246-9

37. Chao, W., and D’Amore, P.A. (2008). IGF2: epigenetic regulation and role in development and disease. Cytokine Growth Factor Rev 19, 111–120. 10.1016/j.cytogfr.2008.01.005

38. Florini, J.R., Ewton, D.Z., and Coolican, S.A. (1996). Growth hormone and the insulin-like growth factor system in myogenesis. Endocr Rev 17, 481–517. 10.1210/edrv-17-5-481

39. Du, L., Lin, L., Li, Q., Liu, K., Huang, Y., Wang, X., Cao, K., Chen, X., Cao, W., Li, F., et al. (2019). IGF-2 Preprograms Maturing Macrophages to Acquire Oxidative Phosphorylation-Dependent Anti-inflammatory Properties. Cell Metab 29, 1363–1375 e1368. 10.1016/j.cmet.2019.01.006

40. Wang, Y., Han, J., Yang, G., Zheng, S., Zhou, G., Liu, X., Cao, X., Li, G., Zhang, B., Xie, Z., et al. (2024). Therapeutic potential of the secreted Kazal-type serine protease inhibitor SPINK4 in colitis. Nat Commun 15, 5874. 10.1038/s41467-024-50048-y

41. Shimoda, M., Horiuchi, K., Sasaki, A., Tsukamoto, T., Okabayashi, K., Hasegawa, H., Kitagawa, Y., and Okada, Y. (2016). Epithelial Cell-Derived a Disintegrin and Metalloproteinase-17 Confers Resistance to Colonic Inflammation Through EGFR Activation. EBioMedicine 5, 114–124. 10.1016/j.ebiom.2016.02.007

42. Kuo, W.T., Shen, L., Zuo, L., Shashikanth, N., Ong, M., Wu, L., Zha, J., Edelblum, K.L., Wang, Y., Wang, Y., et al. (2019). Inflammation-induced Occludin Downregulation Limits Epithelial Apoptosis by Suppressing Caspase-3 Expression. Gastroenterology 157, 1323–1337. 10.1053/j.gastro.2019.07.058

43. Collins, S.L., Stine, J.G., Bisanz, J.E., Okafor, C.D., and Patterson, A.D. (2023). Bile acids and the gut microbiota: metabolic interactions and impacts on disease. Nat Rev Microbiol 21, 236–247. 10.1038/s41579-022-00805-x

44. Jin, W.B., Xiao, L., Jeong, M., Han, S.J., Zhang, W., Yano, H., Shi, H., Arifuzzaman, M., Lyu, M., Wang, D., et al. (2025). Microbiota-derived bile acids antagonize the host androgen receptor and drive anti-tumor immunity. Cell 188, 2336–2353 e2338. 10.1016/j.cell.2025.02.029

45. Johansson, M.E., Phillipson, M., Petersson, J., Velcich, A., Holm, L., and Hansson, G.C. (2008). The inner of the two Muc2 mucin-dependent mucus layers in colon is devoid of bacteria. Proc Natl Acad Sci U S A 105, 15064–15069. 10.1073/pnas.0803124105

46. Park, S.W., Zhen, G., Verhaeghe, C., Nakagami, Y., Nguyenvu, L.T., Barczak, A.J., Killeen, N., and Erle, D.J. (2009). The protein disulfide isomerase AGR2 is essential for production of intestinal mucus. Proc Natl Acad Sci U S A 106, 6950–6955. 10.1073/pnas.0808722106

47. Chen, Y.C., Lu, Y.F., Li, I.C., and Hwang, S.P. (2012). Zebrafish Agr2 is required for terminal differentiation of intestinal goblet cells. PLoS One 7, e34408. 10.1371/journal.pone.0034408

48. Xia, R., Zhang, Q., Xia, D., Hao, Q., Ding, Q., Ran, C., Yang, Y., Cao, A., Zhang, Z., and Zhou, Z. (2023). The direct and gut microbiota-mediated effects of dietary bile acids on the improvement of gut barriers in largemouth bass (Micropterus salmoides). Anim Nutr 14, 32–42. 10.1016/j.aninu.2023.03.008

49. Peng, X.R., Feng, L., Jiang, W.D., Wu, P., Liu, Y., Jiang, J., Kuang, S.Y., Tang, L., and Zhou, X.Q. (2019). Supplementation exogenous bile acid improved growth and intestinal immune function associated with NF-kappaB and TOR signalling pathways in on-growing grass carp (Ctenopharyngodon idella): Enhancement the effect of protein-sparing by dietary lipid. Fish Shellfish Immunol 92, 552–569. 10.1016/j.fsi.2019.06.047

50. Li, Y., Wang, S., Hu, Y., Cheng, J., Cheng, X., Cheng, P., and Cui, Z. (2021). Dietary bile acid supplementation reveals beneficial effects on intestinal healthy status of tongue sole (Cynoglossus semiliaevis). Fish Shellfish Immunol 116, 52–60. 10.1016/j.fsi.2021.06.020

51. Fujii, M., Matano, M., Toshimitsu, K., Takano, A., Mikami, Y., Nishikori, S., Sugimoto, S., and Sato, T. (2018). Human Intestinal Organoids Maintain Self-Renewal Capacity and Cellular Diversity in Niche-Inspired Culture Condition. Cell Stem Cell 23, 787–793 e786. 10.1016/j.stem.2018.11.016

52. Sakatani, T., Kaneda, A., Iacobuzio-Donahue, C.A., Carter, M.G., de Boom Witzel, S., Okano, H., Ko, M.S., Ohlsson, R., Longo, D.L., and Feinberg, A.P. (2005). Loss of imprinting of Igf2 alters intestinal maturation and tumorigenesis in mice. Science 307, 1976–1978. 10.1126/science.1108080

53. Ziegler, A.N., Feng, Q., Chidambaram, S., Testai, J.M., Kumari, E., Rothbard, D.E., Constancia, M., Sandovici, I., Cominski, T., Pang, K., et al. (2019). Insulin-like Growth Factor II: An Essential Adult Stem Cell Niche Constituent in Brain and Intestine. Stem Cell Reports 12, 816–830. 10.1016/j.stemcr.2019.02.011

54. Venkatasamy, L., Iannucci, J., Pereverzev, A., Hoar, J., Huber, E., Ifegbo, A., Dominy, R., El-Hakim, Y., Mani, K.K., Dabney, A., et al. (2025). Systemic IGF-1 administration prevents traumatic brain injury induced gut permeability, dysmorphia, dysbiosis, and the increased number of immature dentate granule cells. Acta Neuropathol Commun 13, 90. 10.1186/s40478-025-01998-x

55. Zheng, Y., Song, Y., Han, Q., Liu, W., Xu, J., Yu, Z., Zhang, R., and Li, N. (2018). Intestinal epithelial cell-specific IGF1 promotes the expansion of intestinal stem cells during epithelial regeneration and functions on the intestinal immune homeostasis. Am J Physiol Endocrinol Metab 315, E638– E649. 10.1152/ajpendo.00022.2018

56. Chen, Q., Shao, B., Xu, Y.N., Li, X., Ren, S.H., Wang, H.D., Zhang, J.Y., Sun, C.L., Liu, T., Xiao, Y.Y., et al. (2024). IGF2 contributes to the immunomodulatory effects of exosomes from endometrial regenerative cells on experimental colitis. Int Immunopharmacol 140, 112825. 10.1016/j.intimp.2024.112825

57. Chen, L., Zhong, X.L., Cao, W.Y., Mao, M.L., Liu, D.D., Liu, W.J., Zu, X.Y., and Liu, J.H. (2023). IGF2/IGF2R/Sting signaling as a therapeutic target in DSS-induced ulcerative colitis. Eur J Pharmacol 960, 176122. 10.1016/j.ejphar.2023.176122

58. Gadaleta, R.M., van Erpecum, K.J., Oldenburg, B., Willemsen, E.C., Renooij, W., Murzilli, S., Klomp, L.W., Siersema, P.D., Schipper, M.E., Danese, S., et al. (2011). Farnesoid X receptor activation inhibits inflammation and preserves the intestinal barrier in inflammatory bowel disease. Gut 60, 463–472. 10.1136/gut.2010.212159

59. Yang, J.Y., Liu, M.J., Lv, L., Guo, J.R., He, K.Y., Zhang, H., Wang, K.K., Cui, C.Y., Yan, B.Z., Du, D.D., et al. (2022). Metformin alleviates irradiation-induced intestinal injury by activation of FXR in intestinal epithelia. Front Microbiol 13, 932294. 10.3389/fmicb.2022.932294

60. Chen, S., Lin, Y., Shi, H., Miao, L., Liu, B., and Ge, X. (2022). Dietary ferulic acid supplementation improved cottonseed meal-based diet utilization by enhancing intestinal physical barrier function and liver antioxidant capacity in grass carp (Ctenopharyngodon Idellus). Front Physiol 13, 922037. 10.3389/fphys.2022.922037

61. Chen, L., Shi, Y., Li, J., Shao, C., Ma, S., Shen, C., and Zhao, R. (2024). Dietary bile acids improve breast muscle growth in chickens through FXR/IGF2 pathway. Poult Sci 103, 103346. 10.1016/j.psj.2023.103346

62. Mao, X., Cheng, L., Liu, Y., and Wu, Y. (2025). Mechanistic study on the restoration of intestinal barrier integrity and alleviation of inflammatory bowel disease by rhynchophylline via the AhR-NR4A1 pathway. Front Pharmacol 16, 1629012. 10.3389/fphar.2025.1629012

63. Ingram, W.J., Wicking, C.A., Grimmond, S.M., Forrest, A.R., and Wainwright, B.J. (2002). Novel genes regulated by Sonic Hedgehog in pluripotent mesenchymal cells. Oncogene 21, 8196–8205. 10.1038/sj.onc.1205975

64. Cheng, W., Shi, X., Zhang, J., Li, L., Di, F., Li, M., Wang, C., An, Q., and Zhao, D. (2023). Role of PI3K-AKT Pathway in Ultraviolet Ray and Hydrogen Peroxide-Induced Oxidative Damage and Its Repair by Grain Ferments. Foods 12. 10.3390/foods12040806

65. Skinnider, M.A., Squair, J.W., Kathe, C., Anderson, M.A., Gautier, M., Matson, K.J.E., Milano, M., Hutson, T.H., Barraud, Q., Phillips, A.A., et al. (2021). Cell type prioritization in single-cell data. Nat Biotechnol 39, 30–34. 10.1038/s41587-020-0605-1

66. Trapnell, C., Cacchiarelli, D., Grimsby, J., Pokharel, P., Li, S., Morse, M., Lennon, N.J., Livak, K.J., Mikkelsen, T.S., and Rinn, J.L. (2014). The dynamics and regulators of cell fate decisions are revealed by pseudotemporal ordering of single cells. Nat Biotechnol 32, 381–386. 10.1038/nbt.2859

