## Supplemental Data 1 for "Single-cell transcriptomics reveals holistic intestinal remodeling and a novel FXR/NR4A1-IGF2 regulatory axis driven by dietary bile acids in leopard coral grouper (*Plectropomus leopardus*)"

### Supplementary Figures

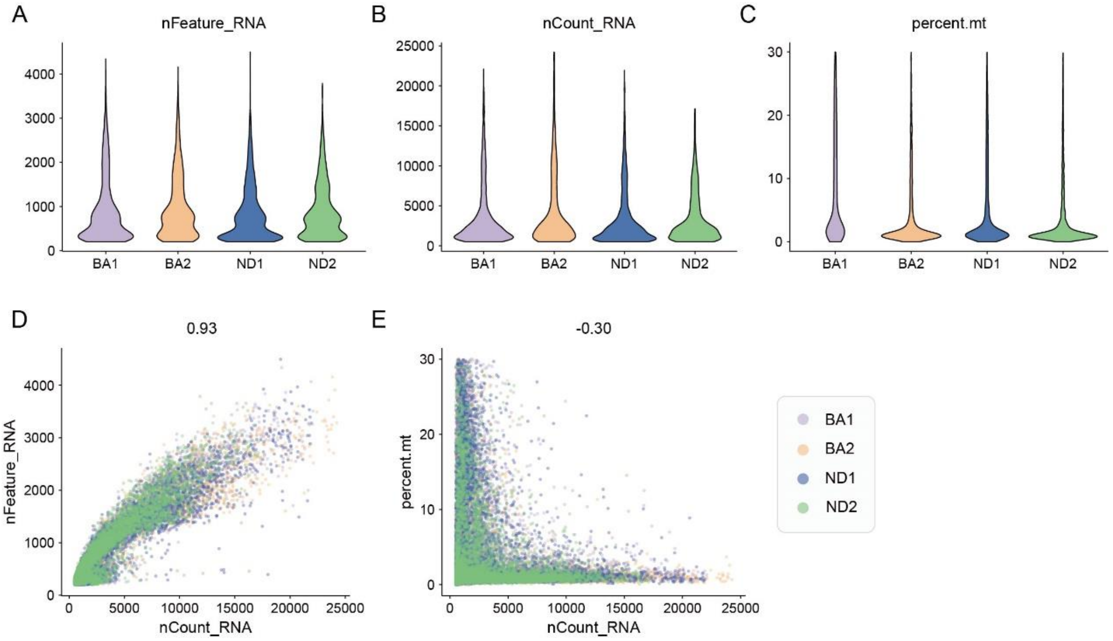


**Figure S1. Overview of the intestinal single-cell data obtained from the BA and ND groups.** **(A)** Violin plot shows the number of genes expressed in each cell. **(B)** Violin plot shows the number of unique molecular identifiers (UMI) in each cell. **(C)** Violin plot shows the proportion of mitochondrial genes in each cell. **(D)** Pearson correlation coefficients between UMI counts (nCount) and expressed genes (nFeature). **(E)** Pearson correlation coefficients between UMI counts (nCount) and mitochondrial gene expression percentage (percent.mt). ND, normal diet; BA, bile acid.

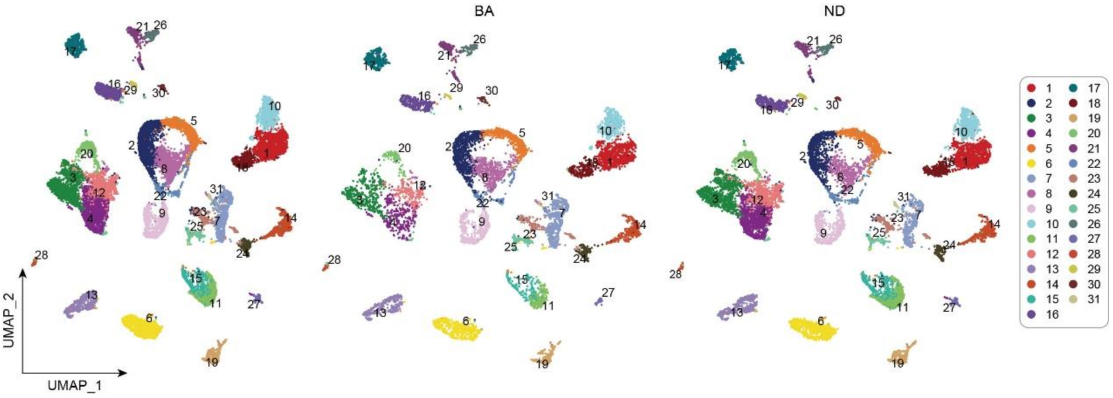


**Figure S2. UMAP plots show the distribution of cell clusters in BA and ND samples.** Each point represents a cell, and different colors represent different cell clusters.

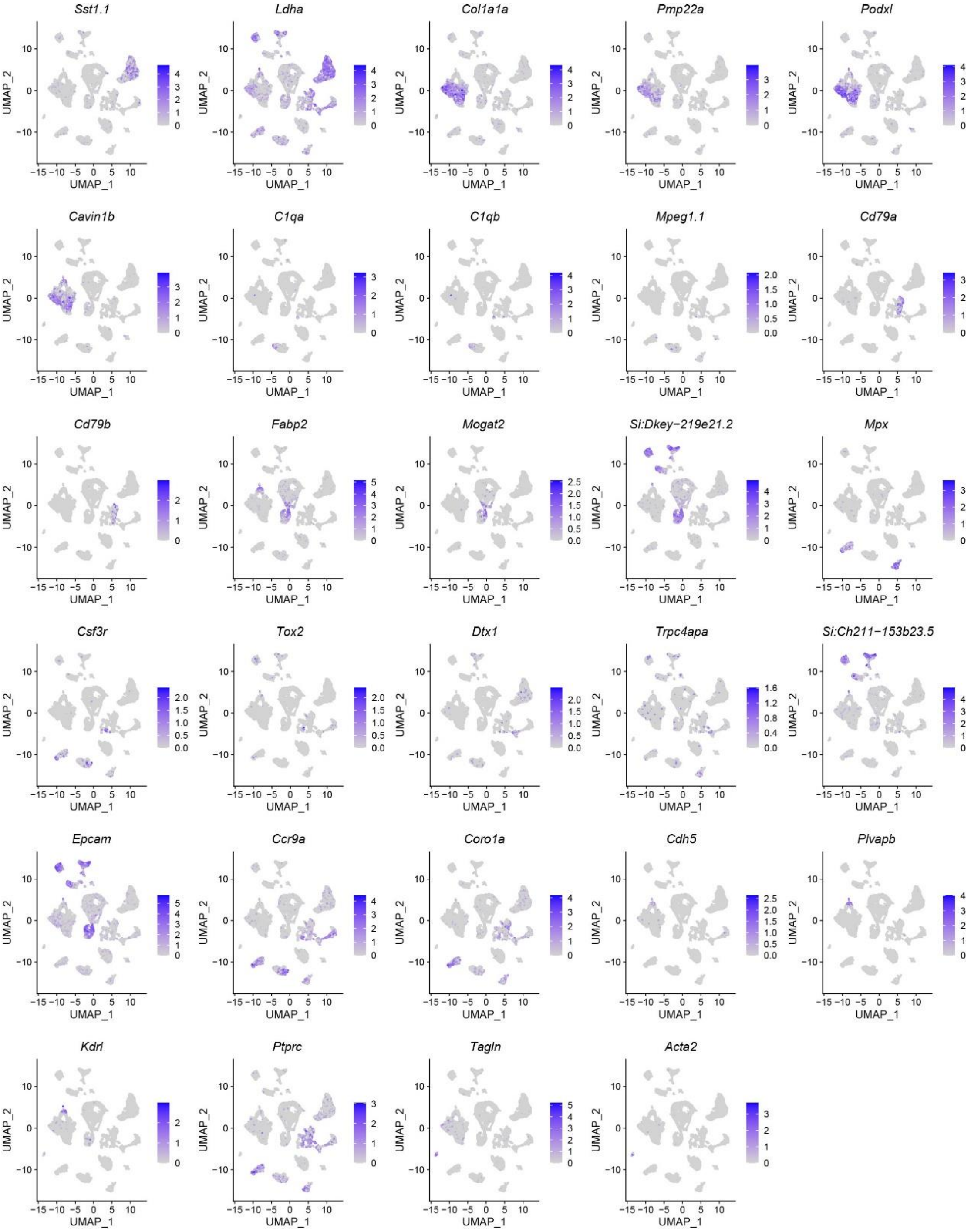


**Figure S3. UMAP plots show the expression levels of the representative marker genes.** The color intensity indicates the relative transcript level of each marker gene.

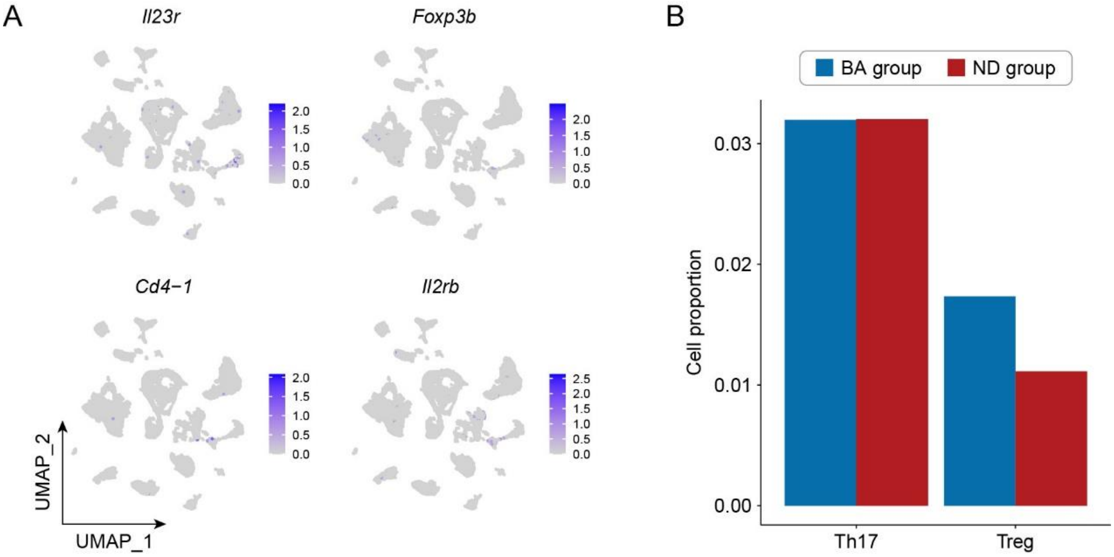


**Figure S4. The BA group exhibited an increased proportion of Treg cells compared with the ND group. (A)** UMAP plots show the expression levels of marker genes for Th17 (*Il23r*) and Treg cells (*Foxp3b*, *Cd4-1*, and *Il2rb*). **(B)** Cell proportion of Th17 and Treg cells in the BA and ND groups. ND, normal diet; BA, bile acid.

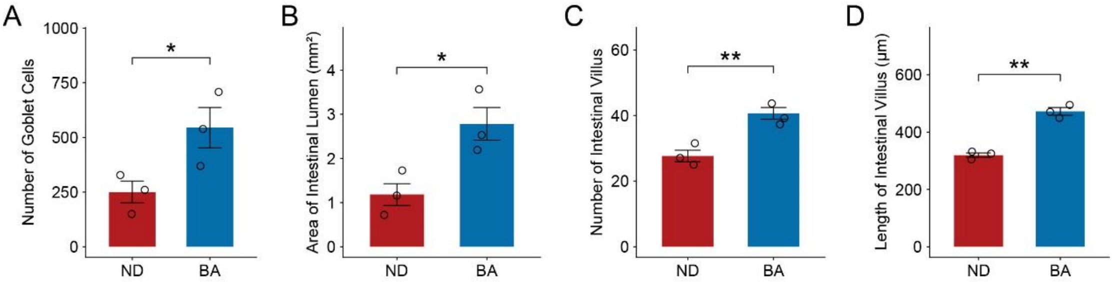


**Figure S5. Comparison of goblet cell number (A), intestinal lumen area (B), villus number (C), and villus length (D) between the ND group and the BA group.** Measurements were based on H&E-stained intestinal sections. $*P < 0.05$, $**P < 0.01$, as determined by t test. Data are presented as the means ± SEMs.

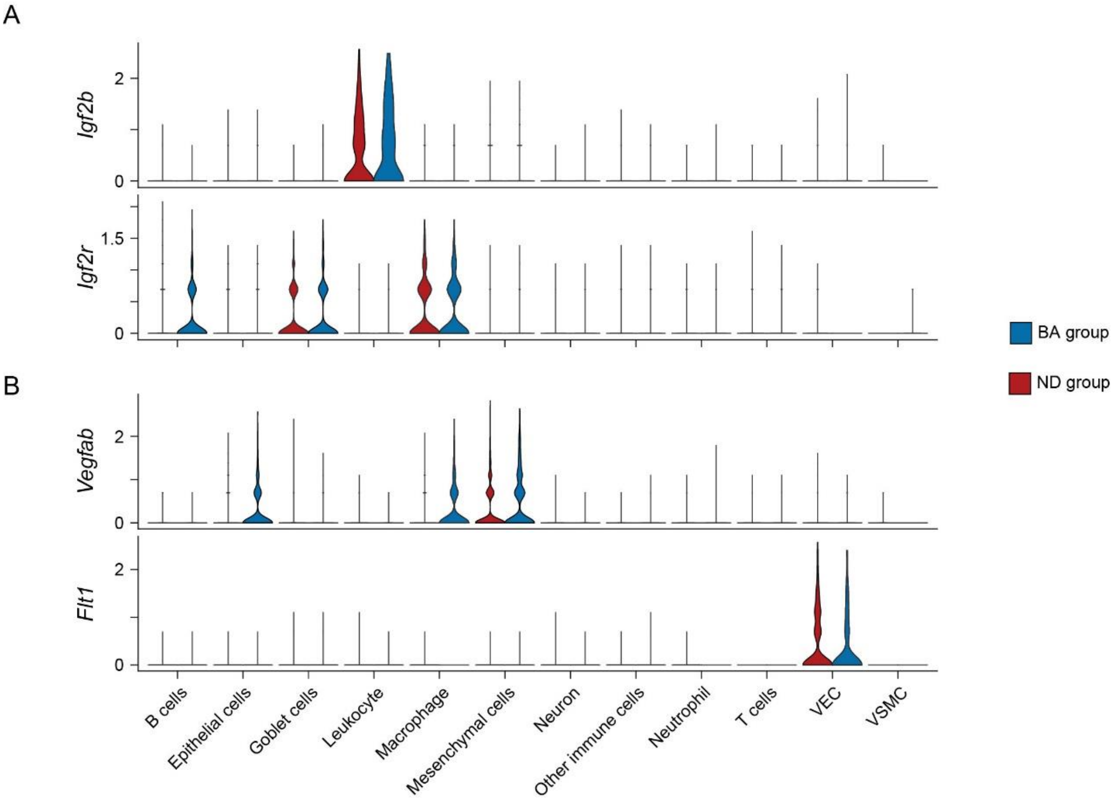



**Figure S6. Comparison of IGF (A) and VEGF (B) signaling pathway gene expression across different cell types in the BA and ND groups.** ND, normal diet; BA, bile acid; VEC, vascular endothelial cells; VSMC, vascular smooth muscle cells.

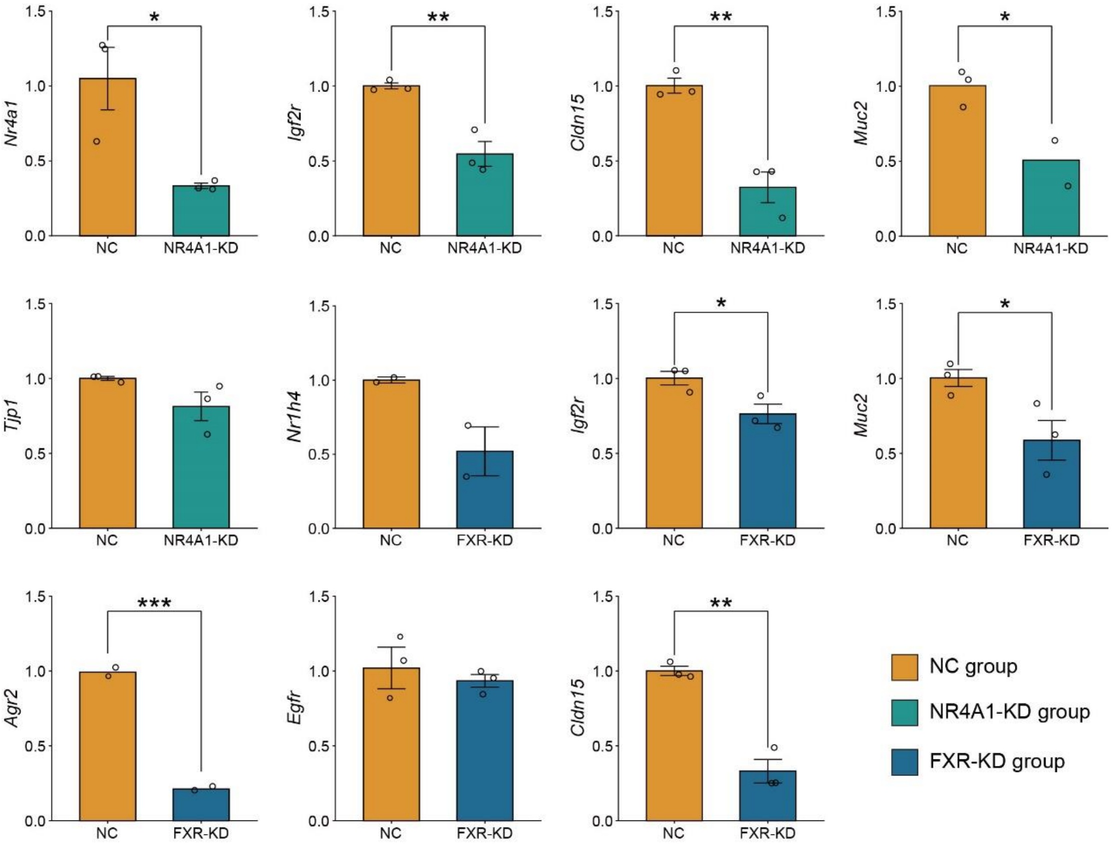


**Figure S7. Effects of NR4A1 and FXR knockdown on IGF-associated and barrier-related gene expression.** Relative mRNA expression of *Nr4a1*, *Igf2r*, *Cldn15*, *Muc2* and *Tjp1* after NR4A1 knockdown, and of *Nr1h4*, *Igf2r*, *Muc2*, *Agr2*, *Egfr* and *Cldn15* after FXR (*Nr1h4*) knockdown, compared with negative-control siRNA (NC). Expression was measured by RT-qPCR. *$P < 0.05$, **$P < 0.01$, ***$P < 0.001$, as determined by t test. Data are presented as the means ± SEMs.
